# Distributed and complementary dopamine signals during fear learning

**DOI:** 10.64898/2026.12.13.773143

**Authors:** Takaaki Ozawa, Kazuhiro Umemoto, Ryotaro Iwamoto, Yuma Matsumoto, Moe Nakamura, Yoshinobu Oyama, Tomohiro Shibata, Tom Macpherson, Takatoshi Hikida

## Abstract

Dopamine is released in many regions engaged in fear learning. Although dopamine neurons are heterogeneous, how their signals are distributed and integrated during a single aversive event remains unknown. Here, we show that the same event is represented as a signed aversive prediction error in the nucleus accumbens (NAc), aversive salience in the orbitofrontal cortex (OFC), and valence-independent salience in the basolateral amygdala (BLA). We recorded dopamine simultaneously in the three targets of the same mice throughout differential fear conditioning. Shocks increased OFC and BLA dopamine but decreased NAc dopamine, and cue responses developed in the same directions. NAc dopamine reversed direction between omitted and unpredicted shocks, whereas OFC and BLA dopamine responded regardless of prediction. Each region carried a distinct mixture of other events. Furthermore, the three signals were not redundant, together carrying more cue information than any one alone. Fear learning relies on distributed, complementary dopamine signals.

## Introduction

Predicting future danger is essential for survival. Such learning depends not on a single brain region, but on several regions acting together.^1–3^ Across the brain, information specific to single regions and information shared among many are represented in parallel, so that the whole carries more than the sum of its parts.^4–8^ Dopamine neurons in the ventral tegmental area (VTA) project to many forebrain regions^9–11^ and, as a neuromodulator, shape how information is represented in each region^12^ and how activity is coordinated among them.^13^ However, it remains unknown what signal each target receives during a single aversive event, and whether those signals act in combination.

Dopamine is required for fear learning as well as reward learning. Indeed, cue-dependent fear conditioning fails in mice that cannot synthesize it.^14^ VTA dopamine neurons encode the difference between predicted and actual outcomes as a reward prediction error,^15–17^ whereas for aversive outcomes some neurons respond in the opposite direction, which has been interpreted as an aversive prediction error.^18–20^ However, the population is not uniform: some neurons are inhibited by aversive stimuli while others are excited by them, and these two types of neurons are spatially segregated within the midbrain.^21–23^ Furthermore, individual dopamine neurons can encode several variables simultaneously, a property known as multiplexing, and subpopulations specialized for particular variables are spatially segregated.^24,25^ Anatomically, subpopulations defined by their projection target are topographically organized within the VTA^9,10,26^ and are biased toward different inputs.^10,27^ Therefore, heterogeneous representations in VTA dopamine neurons may be organized by depending on their target.

Fear learning requires circuits across the cortex, basal ganglia, and limbic system, and the traditional focus on the amygdala has been broadened to include the prefrontal cortex and striatum.^1^ Specifically, the orbitofrontal cortex (OFC) and nucleus accumbens (NAc) are necessary to use cues for danger and safety accurately,^28–31^ and NAc neurons signal both threat and reward.^32^ The basolateral amygdala (BLA) is thought to be where cues and aversive outcomes become associated.^33–36^ The dopamine signals in these regions have been studied, but their interpretation remains debated. In the NAc, aversive cues and stimuli have been reported to decrease dopamine in some studies and to increase it in others,^37–43^ but, to our knowledge, no study has shown a signal that tracks both the valence of the outcome and the difference from a prediction. In the BLA, dopamine has been suggested to represent salience, the magnitude of an event irrespective of its valence, rather than value,^44–46^ but also to support learning related to reward identity.^47^ In the OFC, dopamine recordings during aversive learning have yet to be reported. Furthermore, it is not known how the heterogeneous, multiplexed representations seen in VTA cell bodies are reflected in dopamine release in each region.

Because previous studies used different animals and different tasks, it is unclear whether variation between regions reflects the regions recorded or differences in experimental conditions.^42^ Simultaneous multi-site recording^48^ of dopamine in the same animals has begun to address this issue. Such recordings show that responses to aversive stimuli and their predictive cues differ between regions,^49^ and that sensory intensity and reward prediction error are weighted differently across targets.^50^ However, it remains unclear how these responses evolve across successive days of fear conditioning, or whether they encode an aversive prediction error when expected outcomes are omitted or unpredicted outcomes occur. Furthermore, cross-region comparisons have focused on responses to cues and outcomes, leaving unresolved how dopamine signals across regions represent other task events and behaviors. Finally, it is unknown whether combining dopamine signals across regions provides more information than any single region’s signal and, if so, how much each region contributes.

Here, we used multi-site fiber photometry with the dopamine sensor GRAB-DA2m^51^ to record dopamine in the OFC, NAc, and BLA of the same mice throughout auditory differential fear conditioning and in tests with unpredicted and omitted shocks. We found that the same aversive event evoked a different signal in each target, that each region reflected a distinct mixture of task events and behaviors, and that these three signals were not redundant but complementary, together carrying more information about the threat cue than any one alone.

## Results

### VTA dopamine neurons projecting to the OFC, NAc, and amygdala are topographically organized and release dopamine with region-specific kinetics

VTA dopamine axons were observed in the OFC, NAc, and amygdala (Figures 1A and S1A). To examine whether the same VTA neurons innervate all three targets, we injected cholera toxin subunit B (CTb) into each target, using a different fluorophore for each, and mapped the retrogradely labeled neurons in the VTA (Figures 1B–1D). No neuron was labeled by more than one tracer, indicating that largely separate populations innervate the three targets. For every target, more than 80% of these neurons were positive for tyrosine hydroxylase (Figure 1E); therefore, the projections are predominantly dopaminergic. The labeled neurons were topographically organized. Their positions differed between targets along all three axes, and NAc-projecting neurons were more medial than the OFC- and amygdala-projecting neurons (Figure 1F). We then compared the time course of release. In DAT-cre mice, we expressed the red-shifted channelrhodopsin ChrimsonR^52^ in VTA dopamine neurons and the dopamine sensor GRAB-DA2m^51^ in the lateral OFC (hereafter referred to as OFC), the NAc core (hereafter referred to as NAc), and the BLA (Figures 1G and 1H). We stimulated the VTA with 1-s light trains at 5 to 50 Hz and recorded dopamine in the three regions simultaneously (Figure S1B). Stimulation increased dopamine in all three regions in a frequency-dependent manner (Figure 1I). The area under the response exceeded the prestimulus baseline at every frequency in every region, and was increased at each step from 5 to 50 Hz (Figure 1J). Control mice expressing tdTomato without ChrimsonR showed no such increase (Figures S2A and S2B). The kinetics differed between regions as well. The response peaked earlier in the NAc than in the OFC or the BLA, and dopamine decayed faster there too (Figures 1K and 1L). Further measures are given in Figures S2C–S2E.

**Figure 1.**
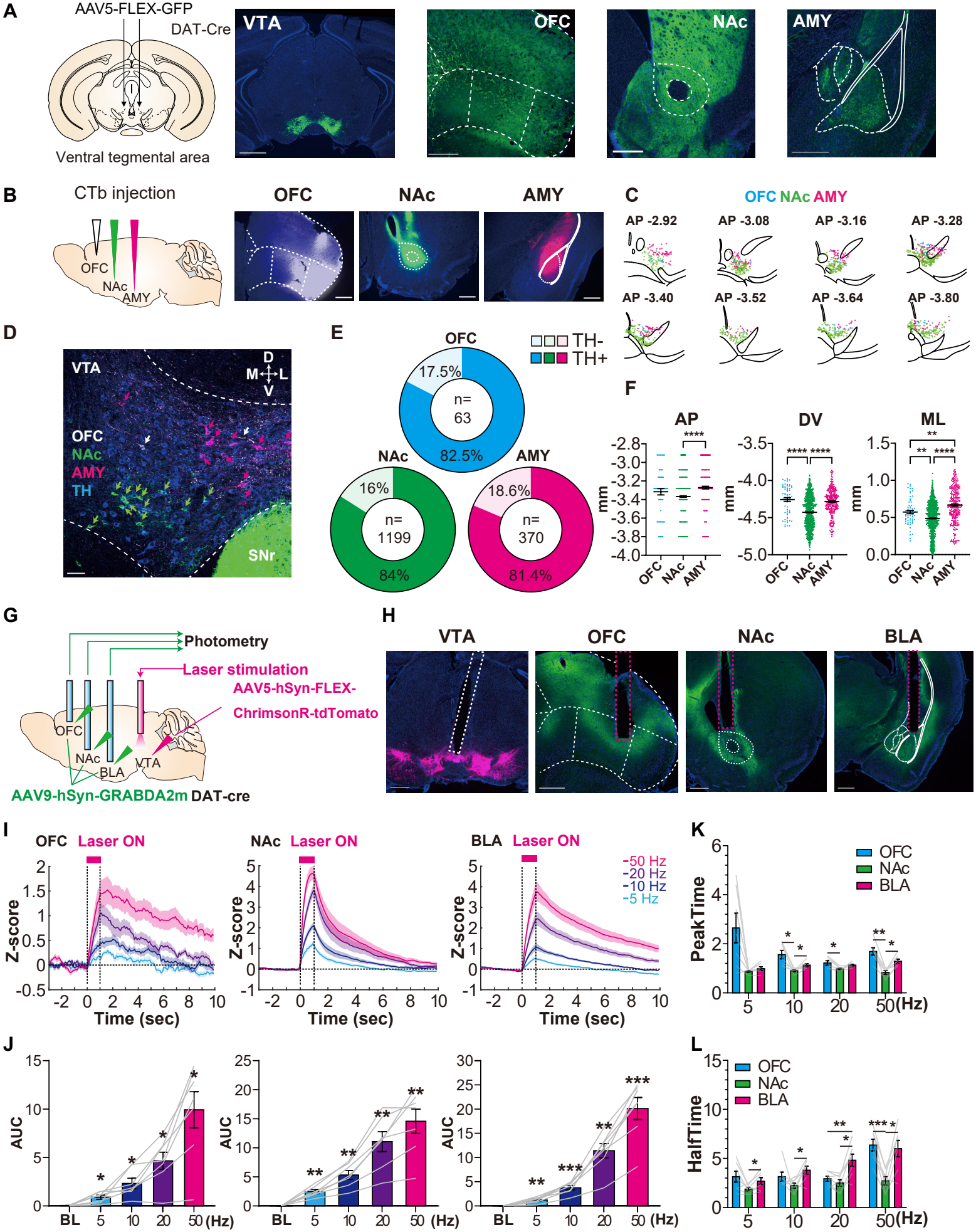
VTA dopamine neurons projecting to the OFC, NAc, and AMY are topographically organized, and activation of VTA dopamine neurons evokes dopamine release with region-specific kinetics. (A) GFP (green) in axons of VTA dopamine neurons of one DAT-cre mouse injected with AAV5-FLEX-GFP into the VTA. Scale bars, 1 mm (VTA, OFC, and amygdala) and 500 µm (NAc). (B) Retrograde tracing with cholera toxin subunit B (CTb) conjugated to Alexa Fluor 488, 555, or 647, injected into the OFC, NAc, and amygdala (AMY) of the same hemisphere (one of the dye assignments is shown). Right, injection sites. Scale bars, 500 µm. (C) Positions of the CTb-labeled neurons of F on eight atlas levels (AP −2.92 to −3.80 mm from bregma). Cyan, OFC-projecting; green, NAc-projecting; magenta, AMY-projecting. (D) Confocal image of the VTA. Arrows, CTb-labeled neurons (white, OFC; green, NAc; magenta, AMY). SNr, substantia nigra pars reticulata; D, dorsal; V, ventral; M, medial; L, lateral. Scale bar, 50 µm. (E) Fraction of tyrosine hydroxylase-positive (TH+) and TH-negative (TH−) neurons among those labeled from each region, pooled from 6 mice: 82.5% of 63 neurons labeled from the OFC, 84.0% of 1,199 from the NAc and 81.4% of 370 from the AMY were TH+. (F) AP, dorsoventral (DV), and mediolateral (ML) coordinates (mm) of the labeled neurons: all 63 labeled from the OFC, of which 52 were TH+, and the 1,007 and 301 TH+ neurons labeled from the NAc and AMY (n = 6 mice, all male). Dots, neurons; lines, mean ± SEM. Tukey’s test after a one-way ANOVA with neurons as the unit; \*\**p* < 0.01, \*\*\*\**p* < 0.0001. (G) Optogenetic experiment: ChrimsonR in VTA dopamine neurons and GRAB-DA2m in the OFC, NAc, and BLA of DAT-cre mice, with optical fibers above the recording sites and the VTA. (H) ChrimsonR-tdTomato (magenta) in the VTA and GRAB-DA2m (green) in the OFC, NAc, and BLA. Scale bars, 500 µm. (I) GRAB-DA2m signals (z-score) aligned to the onset of a 1-s laser stimulation at 5, 10, 20, or 50 Hz. Magenta bars, laser on. (J) Area under the positive part of the trace from 0 to 10 s after stimulation onset (AUC) at each frequency. BL, the same measure before stimulation onset. (K) Time from stimulation onset to the peak (Peak Time, s). (L) Time from stimulation onset to the half-decay point (Half Time, s). Blue in A and H, DAPI; in B and D, immunostaining for TH. Dashed and solid lines, borders of brain regions and, in H, fiber tracks. I–L, mean ± SEM; gray lines, individual mice; n = 7 mice (2 male, 5 female), the same mice in I–L. (J) Tukey’s test; comparisons with BL are shown. (K and L) Tukey’s test between regions within each frequency. \**p* < 0.05, \*\**p* < 0.01, \*\*\**p* < 0.001. See also Figures S1 and S2 and Table S1.

### Dopamine responses to shocks and rewards, and the reinforcing effect of dopamine release, differ across the OFC, NAc, and BLA

We next compared dopamine responses to aversive and rewarding stimuli of graded intensity by recording in the same mice throughout (Figure 2). Foot shocks of 0.2, 0.6, and 1.0 mA increased dopamine in the OFC and BLA, and the response scaled with intensity: in both regions, every pair of intensities differed (Figures 2A and 2C). In the NAc, the same shocks decreased dopamine, and the decrease also scaled with intensity, although only the 1.0-mA and 0.2-mA shocks differed. Mice then licked a spout for water, 5% sucrose, or 10% sucrose, and we measured dopamine after the first lick (Figure 2B). The response increased with sucrose concentration in the NAc and BLA, where 10% sucrose evoked more dopamine than water or 5% sucrose, whereas the responses to the three solutions did not differ in the OFC (Figure 2C). Plotting the response to the strongest shock against the response to 10% sucrose placed the three regions in different parts of the plane (Figure 2D). The OFC responded strongly to the shock and hardly to sucrose, the BLA positively to both, and the NAc negatively to the shock and positively to sucrose; the NAc differed from both of the other regions. Weaker stimuli gave the same arrangement (Figure S3C).

**Figure 2.**
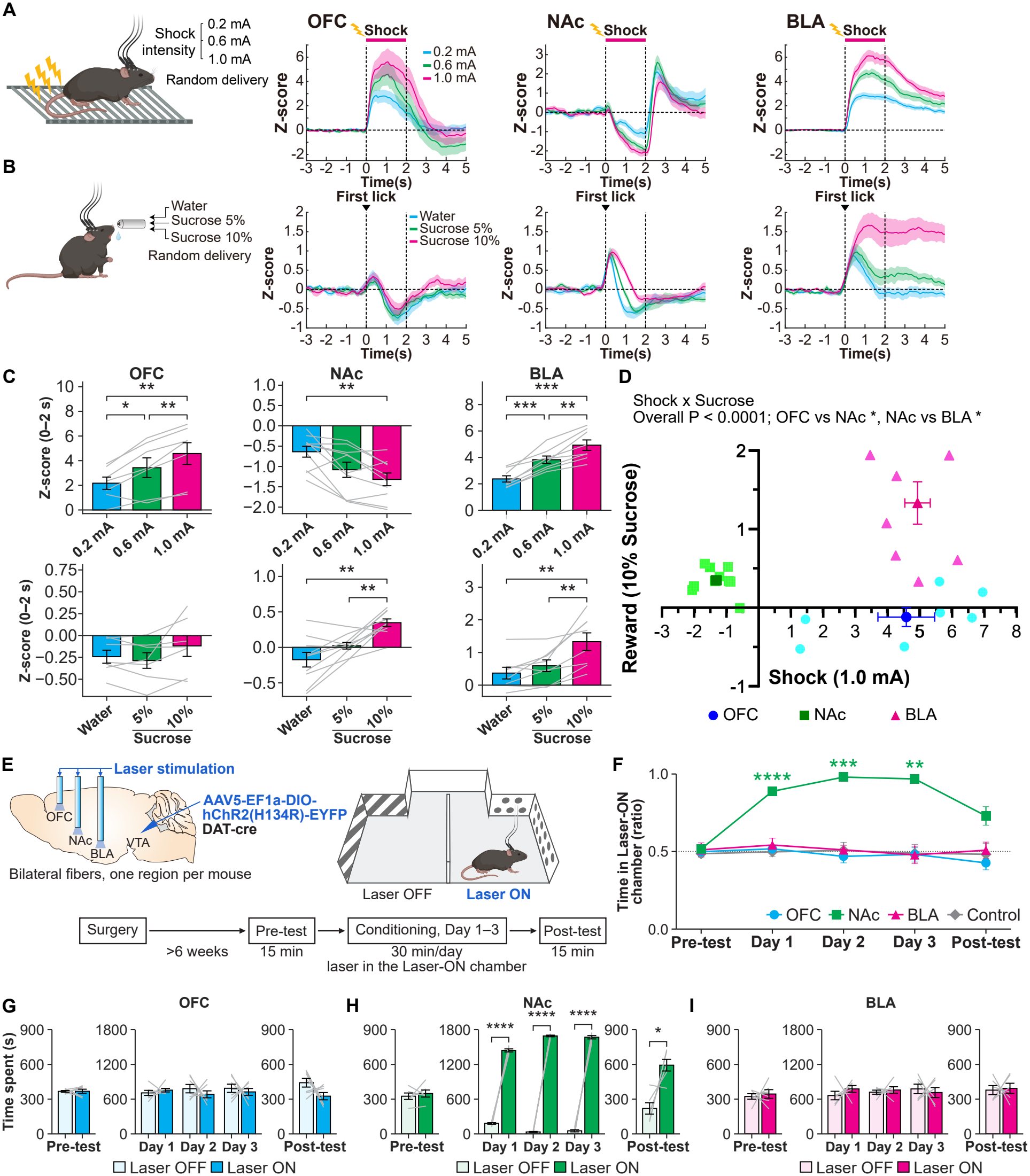
Dopamine responses to foot shock and to reward differ across the OFC, NAc, and BLA, and dopamine release in the NAc, but not in the OFC or BLA, drives real-time place preference. (A) Dopamine responses to foot shocks (2 s) of 0.2, 0.6, and 1.0 mA, 5 trials each. Left, design; right, GRAB-DA2m signals (z-score) aligned to shock onset. Magenta bar, shock; dashed lines, 0 and 2 s after shock onset and z = 0. (B) Dopamine responses to water, 5% sucrose, and 10% sucrose, 20 trials each, delivered at the first lick (triangle); dashed lines as in A. (C) Mean z-score during the 2 s after shock onset (top) or after the first lick (bottom). Tukey’s test; each shock response was also compared with the preshock baseline by a one-sample t-test with Holm–Šídák correction (all nine differed; not marked). (D) Response to the 1.0-mA shock against that to 10% sucrose, per mouse (small symbols) and per region (large symbols). Circles, OFC; squares, NAc; triangles, BLA. Text, permutation tests of the region centroids with Holm–Šídák correction. (E) Real-time place preference (RT-PP) test: ChR2 (EYFP in controls) in VTA dopamine neurons of DAT-cre mice and fibers in the OFC, NAc, or BLA (one region per mouse); laser on in the Laser-ON chamber on three conditioning days, between a pre-test and a post-test without stimulation. (F) Fraction of time in the Laser-ON chamber [Laser-ON/(Laser-ON + Laser-OFF)]. Dotted line, 0.5. Asterisks, comparisons with controls (group color); Tukey’s test. (G–I) Time in the Laser-OFF (light) and Laser-ON (dark) chambers for mice with fibers in the OFC (G), NAc (H), or BLA (I). Paired t-tests (pre-test and post-test) and Laser OFF versus Laser ON on each conditioning day with Holm–Šídák correction. Traces and bars, mean ± SEM; gray lines, individual mice. Full statistics are given in Table S1. (A–D) Recordings from 10 male mice: n = 7 in the OFC, 10 in the NAc, and 8 in the BLA; the same mice were recorded in the shock and reward sessions. (E–I) n = 25 mice: 7 with fibers in the OFC (2 male, 5 female) and 6 each with fibers in the NAc, in the BLA, and as EYFP controls, all female. \**p* < 0.05, \*\**p* < 0.01, \*\*\**p* < 0.001, \*\*\*\**p* < 0.0001. See also Figures S3 and S4 and Table S1.

We then asked whether dopamine release in each region also functions as a reinforcer. In DAT-cre mice, we stimulated ChR2-expressing dopamine terminals in the OFC, NAc, or BLA, one region per mouse, whenever the mouse entered one of the two chambers of a real-time place preference test (Figure 2E). On all three conditioning days, mice receiving stimulation of NAc terminals spent more time in the stimulated chamber than control mice (Figure 2F) and when compared against the Laser-OFF chamber (Figure 2H). This preference persisted in a post-test without stimulation (Figure 2H). Stimulation of OFC or BLA terminals did not change the time spent in the stimulated chamber on any day (Figures 2F, 2G, and 2I). NAc stimulation also increased locomotion (Figure S4).

### Fear conditioning strengthens dopamine responses to the shock-predictive cue across regions but weakens the shock response only in the NAc

Mice were first trained to press a lever for a liquid reward, so that fear responses could be measured as the suppression of pressing. They then underwent differential auditory fear conditioning while presses continued to be rewarded, and dopamine was recorded in the three regions (Figure 3A). After a session with both conditioned stimuli (CSs) and no shock (Day 0), one of them (CS+) was followed by a foot shock (the unconditioned stimulus, US) on Days 1–5, while the other (CS−) was not. Mice developed a fear response specific to the CS+. Lever pressing was suppressed more during the CS+ than during the CS− from Day 2 onward (Figures 3B–3D), and freezing, which increased during both CSs from Day 1, was higher during the CS+ on Day 5 (Figures 3E and 3F).

**Figure 3.**
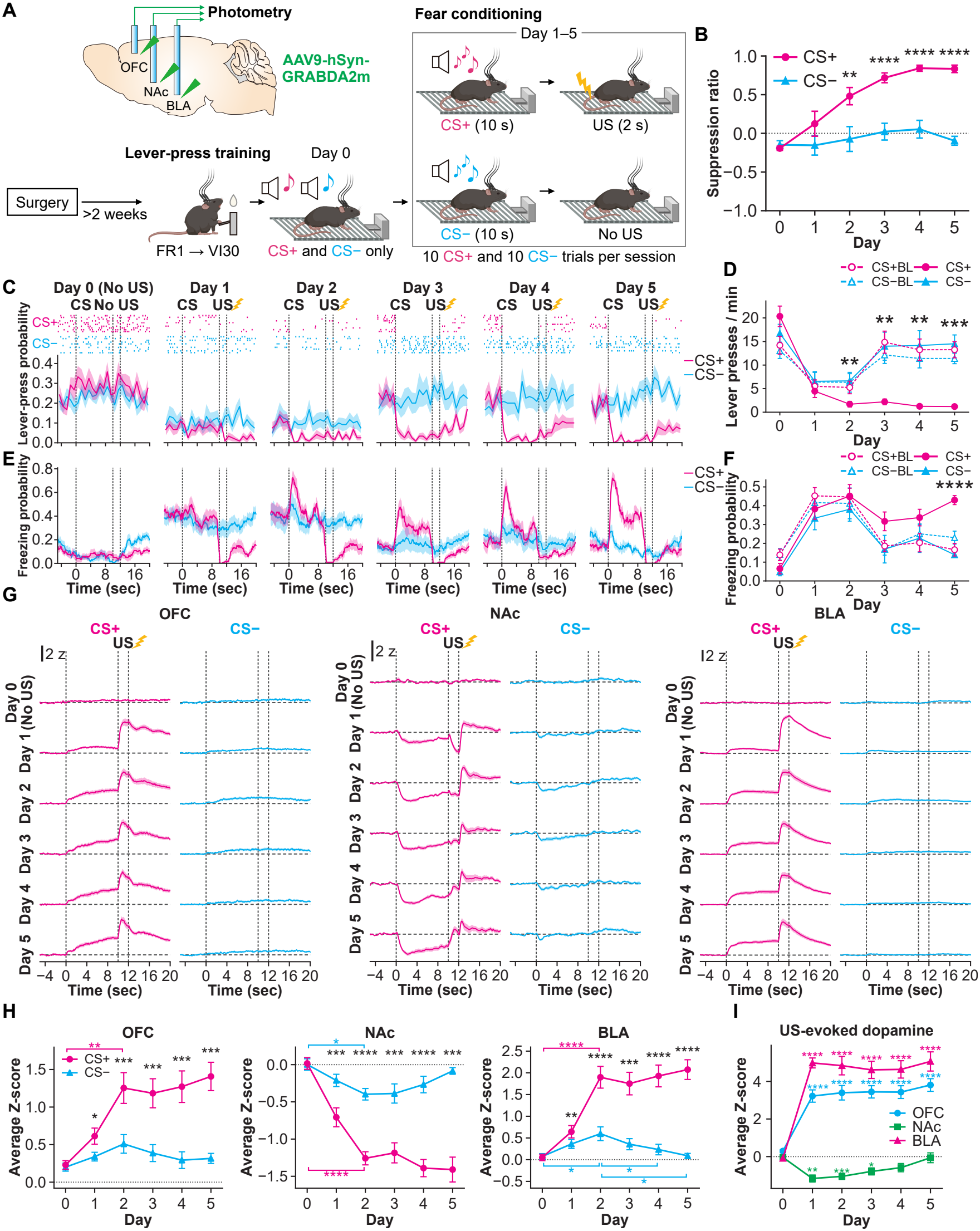
Simultaneous recording reveals opposite CS+ dopamine responses in the NAc versus the OFC and BLA, with shock responses weakening only in the NAc during fear conditioning. (A) Experimental schedule. GRAB-DA2m and optical fibers in the OFC, NAc, and BLA of male wild-type mice given differential fear conditioning while lever pressing continued to be rewarded. Day 0, both conditioned stimuli (CSs) without the unconditioned stimulus (US, a foot shock); Days 1–5, CS+ followed by the US and CS− not. (B) Suppression ratio of lever pressing, (BL − CS)/(BL + CS); BL and CS, presses during the 10 s before and during the CS. (C) Lever pressing aligned to CS onset. Top, one mouse, 10 CS+ (magenta) and 10 CS− (cyan) trials; bottom, lever-press probability. Dashed lines, CS onset (0 s) and US onset and offset (10 and 12 s; no US on Day 0). (D) Lever presses per minute during the CS (0–10 s; filled symbols, solid lines) and the baseline window (BL, −10 to 0 s; open symbols, dashed lines). (E) Freezing probability aligned to CS onset, as in C. (F) Freezing probability during the CS and BL windows, as in D. (G) GRAB-DA2m signals (z-score) aligned to CS onset for CS+ (magenta) and CS− (cyan) trials. Scale bar, 2 z-score units. (H) CS response (mean z-score, 0–10 s). Brackets, differences between days in CS+ (magenta) and CS− (cyan) responses: Tukey’s test over all pairs of days after mixed-effects analyses; of these, Day 0 versus Day 2 and Day 2 versus Days 3, 4, and 5 are marked when *p* < 0.05 (for CS−, none in the OFC). (I) US response on CS+ trials (mean z-score, 10–12 s; on Day 0, the same window without a US). Asterisks, comparisons with Day 0 (region color); Tukey’s test over all pairs of days. Mean ± SEM across mice; n = 12 mice on Days 0–4 and n = 10 on Day 5 (all male; in B on Day 1, n = 11 because the ratio was undefined for one mouse). (B, D, F, and H) Paired t-tests between CS+ and CS− on Days 1–5 with Holm–Šídák correction; Day 0 was not tested. Full statistics are given in Table S1. \**p* < 0.05, \*\**p* < 0.01, \*\*\**p* < 0.001, \*\*\*\**p* < 0.0001. See also Figures S5 and S6, Table S1, and Videos S1 and S2.

Like behavior, dopamine discriminated the cues, and it did so from the first day of conditioning (Figures 3G–3I). In all three regions, the CS response differed between the CS+ and the CS− on every day from Day 1 to Day 5 (Figures 3G and 3H), whereas lever pressing distinguished the cues only from Day 2 and freezing only on Day 5. The form of the response differed between regions and followed the direction of each region’s response to the shock itself (Figure 2C). In the NAc, dopamine dipped during the CS+ and dipped again at the shock from the first day. As conditioning progressed, the dip during the CS+ became larger, while the dip at the shock weakened until it no longer differed from the same window on Day 0 (Figures 3H and 3I). In the OFC and BLA, dopamine instead rose during the CS+ and rose further at the shock (Figure 3G). In these regions, the CS+ response increased with conditioning, already differing from Day 0 on Day 2 (Figure 3H), whereas the response to the shock stayed large, exceeded the Day 0 window on every conditioning day, and showed no effect of day (Figure 3I). In the OFC, dopamine rose steadily throughout the CS+ and was highest just before the shock, whereas in the BLA it rose at the CS onset and stayed elevated (Figure 3G). Both peaked later in the CS+ as conditioning progressed, whereas the NAc dip came earlier (Figure S5A).

Early in conditioning, dopamine also responded transiently to the CS−, in the same direction as to the CS+ in each region. The response was largest on Day 2 and decreased thereafter (Figure 3H). In the NAc and BLA, the Day 2 response differed from Day 0, and in the BLA also from Days 4 and 5, whereas in the OFC no comparison reached significance.

To test whether these signals originate from VTA dopamine neurons, we expressed the inhibitory receptor hM4Di^53^ in VTA dopamine neurons of DAT-cre mice. We then recorded the dopamine response in the three regions after injection of the agonist JHU37160 (JHU60)^54^ or of vehicle (Figures S6A and S6B). JHU60 reduced the responses to unpredicted shocks in all three regions (Figures S6C–S6E). After conditioning with a CS+, it reduced the responses during the CS+ in all three regions as well. The response during the shock that followed the CS+ was likewise reduced in the OFC and BLA, whereas in the NAc it changed from a decrease to an increase (Figures S6F–S6H). Therefore, the signals of all three regions depend, at least in part, on the activity of VTA dopamine neurons.

### Dopamine in the NAc, but not in the OFC or BLA, shows prediction-error-like responses to omitted and unpredicted shocks

The NAc pattern, a dip to the cue that deepened while the dip to the shock weakened, resembles the signature of a reward prediction error in the opposite direction:^15,17^ a response to the outcome that transfers to the predictive cue as the outcome becomes expected. A prediction-error signal should also be absent when the shock is fully predicted, present when it is unpredicted, and reversed in direction when a predicted shock is omitted. To test this, we conditioned mice with a single CS and then ran a test session with three trial types: the CS followed by the shock (predicted shock), the CS without the shock (omission), and the shock without the CS (unpredicted shock) (Figure 4A). During the CS, dopamine decreased in the NAc and increased in the OFC and BLA on both predicted-shock and omission trials, as it had during conditioning (Figures 4B and 4C). At the time of the shock, the three regions diverged (Figure 4D). In the NAc, dopamine did not differ from baseline when the shock was predicted, fell below baseline when it was unpredicted, and rose when a predicted shock was omitted, the omission response exceeding the unpredicted-shock response. A separate session of only omission trials produced the same result (Figure S7D). In the OFC and BLA, an unpredicted shock evoked no larger response than a predicted one, as in a separate session with unpredicted shocks only (Figure S8D).

**Figure 4.**
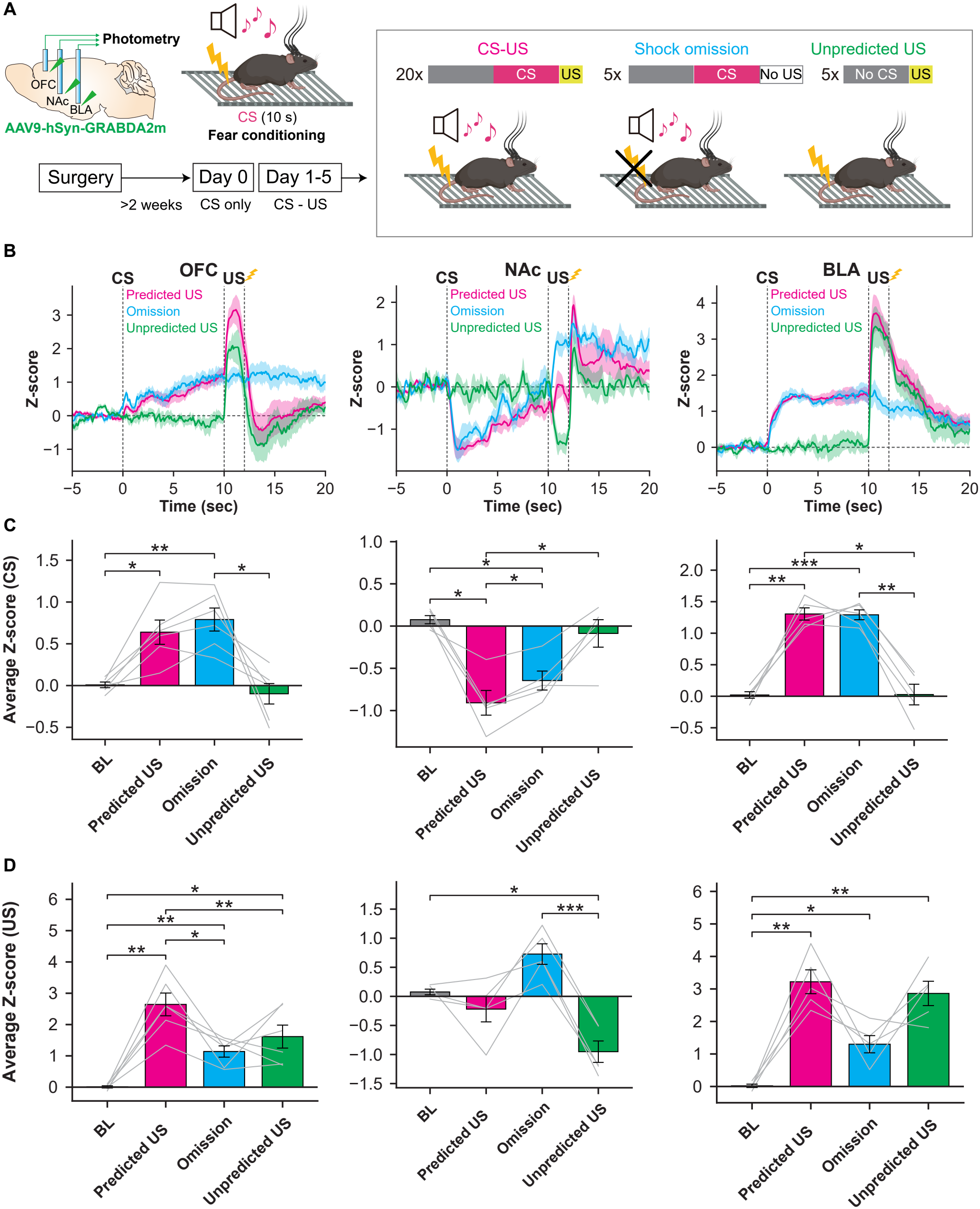
Dopamine in the NAc, but not in the OFC or BLA, shows prediction-error-like responses to omitted and unpredicted shocks. (A) Recording sites as in Figure 3A. After conditioning with a single CS, a test session with 20 CS–US trials (Predicted US), 5 omission trials (CS without the US), and 5 unpredicted-shock trials (US without the CS) in a fixed order. BL, baseline. (B) GRAB-DA2m signals (z-score) aligned to CS onset (Unpredicted US trials, 10 s before the shock). Dashed lines, CS onset and US onset and offset (0, 10, and 12 s). (C) Mean z-score in the CS window (0–10 s) for each trial type and in the baseline window (BL, −1 to 0 s, averaged over trial types). (D) As in C for the US window (10–12 s). Traces and bars, mean ± SEM; gray lines, individual mice. Recordings from 7 mice (6 male, 1 female): n = 6 for the OFC and n = 5 each for the NAc and BLA. (C and D) Tukey’s test; only pairs with *p* < 0.05 are marked. \**p* < 0.05, \*\**p* < 0.01, \*\*\**p* < 0.001. See also Figures S7 and S8 and Table S1.

### Dopamine in each region simultaneously reflects several task and behavioral events, in region-specific proportions

During conditioning, the mice kept pressing the lever and collecting rewards, and dopamine fluctuated around these events as well as around the CSs and the shock (Figure 5A). To estimate how much each event contributed to the signal of each region, we fitted an encoding model^24^ with seven predictors to every session and region: CS+, CS−, US, rewarded head entries (Reward), unrewarded head entries (HE), unrewarded lever presses (Lever), and motor activity (Activity). Each contribution was quantified by the decrease in cross-validated R^2^ when the predictor was removed (ΔR^2^; Figure 5B). The regions differed in the events that accounted for their signals (Figure 5C). In the OFC and BLA, the US made the largest contribution on Day 1 and was still the largest on Day 5, while the contribution of the CS+ grew over the same days from almost nothing. The NAc differed. There, the US contributed little, falling below the CS+ by Day 5, while rewarded head entries contributed most and motor activity also contributed. To compare the regions over all predictors at once, we subjected the ΔR^2^ values of Days 1–5 to a principal component analysis (Figure 5D). The regions were at different positions in the space of the first two components, the pattern over the seven predictors differed between regions within mice, all three pairs differed, and the regions were separated on each day (Figure S9).

**Figure 5.**
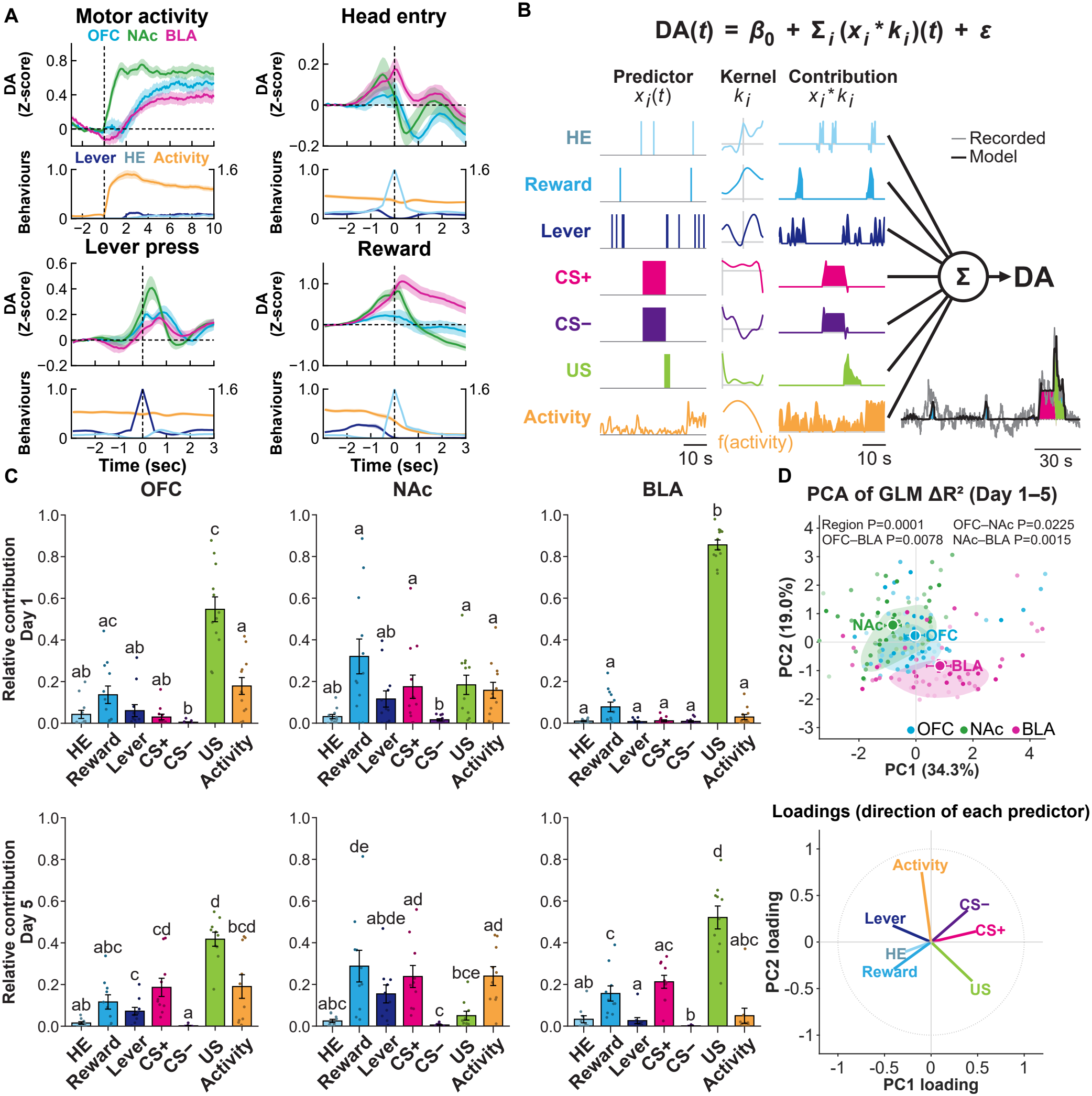
The OFC, NAc, and BLA differ in the task and behavioral events that account for their dopamine signals during fear conditioning. (A) GRAB-DA2m signals (z-score) in the OFC (cyan), NAc (green), and BLA (magenta) and behavioral variables aligned to the onset of motor activity, unrewarded lever presses, unrewarded head entries, and rewarded head entries (Reward), defined in STAR Methods. Activity (orange, right axis), movement from video (a.u.); Lever (navy) and HE (light blue, left axis), fraction of events per 0.5-s bin. Averaged over Days 0–5 within each mouse. (B) Encoding model: DA(t) is the sum of each predictor x_i(t) convolved with its kernel k_i, plus a constant β0 and an error term ε. Predictors: HE (unrewarded head entry), Reward (rewarded head entry), Lever (unrewarded lever press), CS+, CS−, US (foot shock), and Activity (motor activity through a function f). One session is shown (BLA, Day 5). Relative contributions derive from the decrease in cross-validated R^2^ on removing a predictor (STAR Methods). (C) Relative contribution of each predictor on Day 1 (top) and Day 5 (bottom). Dots, individual mice. Bars sharing a letter do not differ: Wilcoxon matched-pairs signed-rank tests between all pairs of predictors with Holm–Šídák correction. (D) Principal component analysis of the ΔR^2^ values of the seven predictors (Days 1–5). Top, scores (PC1, 34.3% and PC2, 19.0% of the variance); small dots, fits colored by region (shade, day); large dots, region centroids; shading, kernel density contour enclosing 50% of the fits. *p* values, within-subject permutation test between regions and pairwise permutation tests with Holm–Šídák correction. Bottom, loadings. Mean ± SEM across mice; n = 12 mice on Day 1 and n = 10 on Day 5, all male. Full statistics are given in Table S1. See also Figure S9 and Table S1.

### Combined dopamine signals distinguish the CS+ from the CS− more accurately than signals from any single region

We trained logistic regression decoders to classify CS+ and CS− trials from the CS responses of all three regions or of a single region, pooling the trials of all mice on each day and scoring the accuracy per mouse (Figures 6A and 6B). On Day 0, before any shock, no decoder performed above chance. On Day 1, the decoders that included the NAc already performed above chance, as did the NAc alone, whereas the OFC or the BLA alone did not; from Day 2, all of them did (Figure 6B). Thus, the cue information present on the first day was largely carried by the NAc. By Day 5, the three-region decoder classified almost all test trials correctly, and each single-region decoder also performed well above chance. Averaged over Days 1–5, the three-region decoder outperformed every single-region decoder (Figure 6C). To ask whether each region contributed to the advantage of the three-region decoder, we tested a three-region decoder on mice that had not been used for training after shuffling the responses of one region (Figures 6D and 6E). The decoder relied on different regions as conditioning progressed: on Day 1, shuffling the NAc decreased accuracy more than shuffling the BLA, whereas on Day 3, shuffling the BLA decreased it most (Figure 6D). Averaged over Days 1–5, shuffling any one region decreased the accuracy of this decoder, least for the OFC and most for the BLA (Figure 6E).

**Figure 6.**
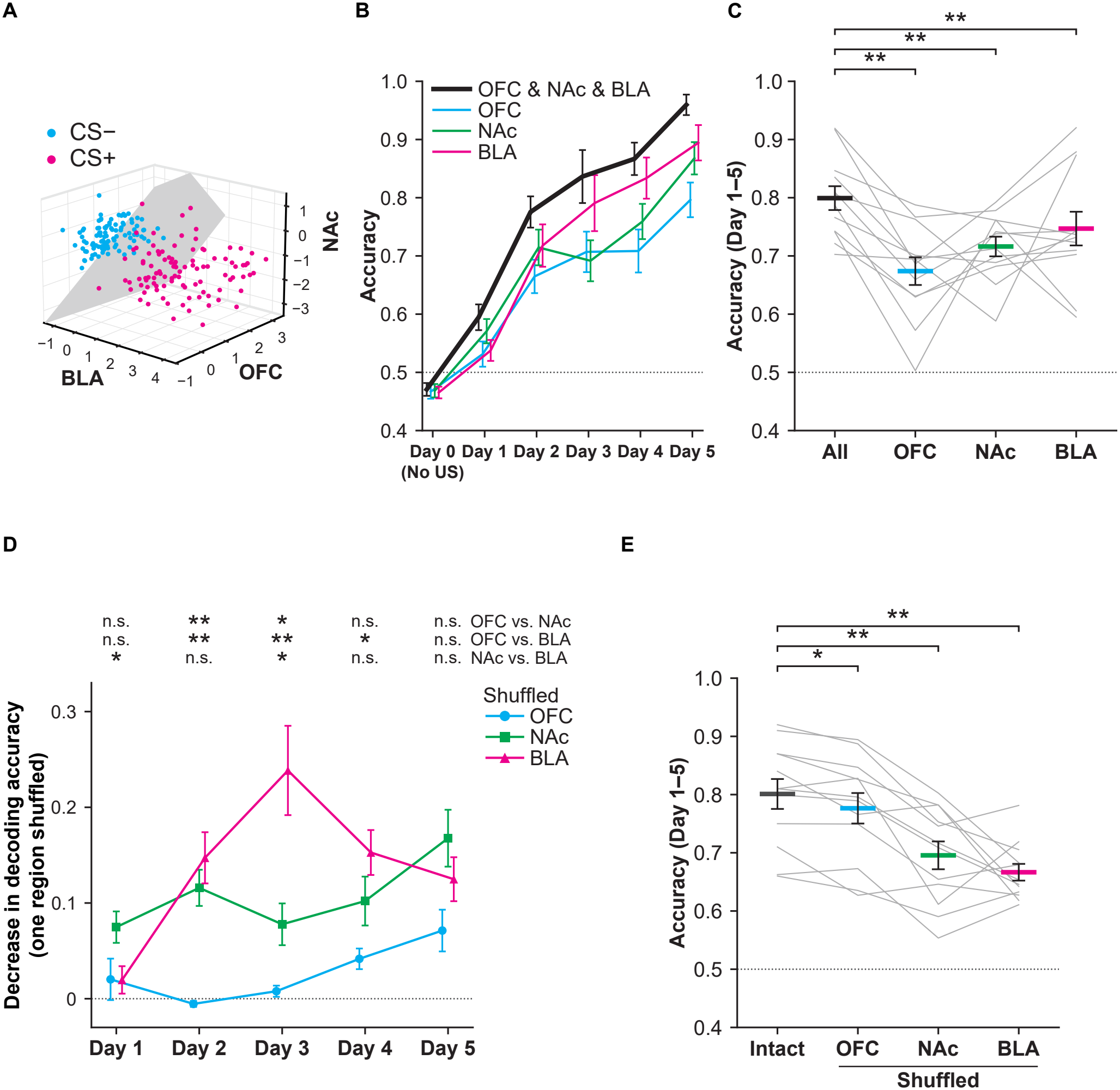
Dopamine responses of the OFC, NAc, and BLA together distinguish CS+ from CS− trials better than any single region. (A) CS responses on Day 5; each dot is one trial (10 mice × 10 CS+ (magenta) and 10 CS− (cyan) trials). Gray plane, decision boundary of a decoder fitted to all Day 5 trials, for illustration. (B) Accuracy of logistic regression decoders classifying CS+ versus CS− trials from the CS responses of all three regions (black) or of one region (colors); trials of all mice were pooled and repeatedly split into training and test sets. Lines and error bars, mean ± SEM of per-mouse accuracy. Wilcoxon signed-rank tests against chance (0.5) for each decoder and day, Holm–Šídák-corrected within day over the seven decoders tested (four shown); results in Table S1, not marked. (C) Per-mouse accuracy of the three-region (All) and single-region decoders in (B), averaged over Days 1–5. Wilcoxon matched-pairs signed-rank tests, All versus each region, with Holm–Šídák correction. (D) Decrease in the accuracy of a three-region decoder tested on mice not used for training, when the CS responses of one region were shuffled. Symbols, comparisons between pairs of regions on each day (rows, pairs; columns, days); n.s., not significant. Wilcoxon matched-pairs signed-rank tests with within-day Holm–Šídák correction. (E) Accuracy of the decoder in (D) with intact and shuffled data, averaged over Days 1–5; it differs from (C) because the decoder in (C) was trained on all mice. Wilcoxon matched-pairs signed-rank tests, intact versus each shuffled region, with Holm–Šídák correction. Dotted lines, chance (B, C, and E) and zero (D). C and E, gray lines, individual mice; bars, mean; error bars, SEM. D, mean ± SEM. One accuracy value per mouse (n = 12 mice on Days 0–4 and n = 10 on Day 5, all male). Full statistics are given in Table S1. \**p* < 0.05, \*\**p* < 0.01. See also Table S1.

## Discussion

Midbrain dopamine neurons signal prediction errors for rewards and aversive events, and their responses to aversive stimuli have been reported to differ according to their projection target.^17,18,49,50^ However, whether a single aversive event is represented differently in each target has remained unknown, because no study had measured dopamine in several targets in the same animals across consecutive days of fear conditioning. In the present study, we recorded dopamine simultaneously in the OFC, NAc, and BLA of individual mice during differential fear conditioning and in tests that manipulated shock predictability. Retrograde tracing, optogenetic stimulation, and chemogenetic inhibition demonstrated that the three signals arise from separate, topographically organized VTA dopamine neurons, and that the direction of each dopamine signal is target-specific (Figures 1B–1J and S6).^9,10,26^ We found that the same aversive event evoked a different signal in each target: a signed aversive prediction error in the NAc, aversive salience in the OFC, and valence-independent salience in the BLA. Each region also reflected a distinct mixture of other task events and behaviors. Furthermore, these signals were not redundant: together they carried more information about the threat cue than any one alone.

The kinetics of release also differed between the targets: after the same stimulation, dopamine peaked earlier and decayed faster in the NAc than in the OFC and BLA (Figures 1K and 1L). It has been reported that in rats, release in the cortex and amygdala is about one-eighth as fast as in the striatum, and uptake about one-fiftieth as fast.^55^ A prediction error is a learning signal in theory, but it must also arrive in time to act: dopamine has been reported to drive spine plasticity in the striatum only within seconds of glutamatergic input,^56^ and a dip as short as 0.4 s suffices in the NAc.^57^ Therefore, it makes sense that dopamine in the NAc, which carries a prediction error, should have the finest temporal resolution. In contrast, slow decay may suit a signal of occurrence and intensity rather than one of prediction error.

We interpret the signal in the NAc core as a signed prediction error for aversive outcomes, the counterpart of the reward prediction error of midbrain dopamine neurons.^15,20^ Specifically, its direction followed the valence of the outcome: shocks decreased dopamine in proportion to their intensity, whereas sucrose increased it with concentration (Figure 2C). Furthermore, its magnitude followed the difference from a prediction. Over conditioning, the dip at the shock weakened while the dip to the cue deepened (Figures 3H and 3I), and in the test session, dopamine did not change at a predicted shock, fell below baseline at an unpredicted one, and rose at omission of a predicted shock (Figure 4D). Both the decrease to the cue and the increase at omission are consistent with the activity pattern of VTA dopamine neurons and earlier recordings of NAc dopamine.^19,38,39,58,59^ However, whether aversive events excite or inhibit these neurons has long been debated.^43^ Increases have been reported in the ventromedial shell^37^ and in the core,^40,60^ whereas one report of the core found prediction and duration rather than value or prediction error;^41^ recording site, species, and method may in part explain this discrepancy.^42^ The increase at omission has also been interpreted as perceptual salience or novelty.^60,61^ However, neither study compared a predicted shock with an unpredicted one, and therefore could not examine whether the direction of the response reverses. In the present study, under a simple cue–shock contingency, omission and unpredicted shock, compared within one session, gave responses in opposite directions, which a salience signal, indifferent to the direction of the error, cannot produce.

A signed signal also suits the output side of the NAc, where activation of D1 receptors in the direct pathway and inactivation of D2 receptors in the indirect pathway have been reported to control reward and aversive learning in a pathway-specific manner.^57,62^ On that account, a signal that rises or falls with the valence of the outcome would activate one of the two pathways and inhibit the other. In the present study, the behavioral effect of optogenetic activation differed between regions. Mice stayed in the stimulated chamber when dopamine terminals were stimulated in the NAc, but not in the OFC or BLA (Figures 2F–2I). These results suggest that dopamine arriving in the NAc is itself reinforcing, whereas dopamine in the OFC or the BLA is not. A signal that follows the valence of an outcome can act as a teaching signal, whereas a salience signal, with no valence attached, cannot.

To our knowledge, OFC dopamine has not previously been recorded during aversive learning. It scaled with shock intensity but was unaffected by sucrose concentration (Figure 2C). Furthermore, it lacked the signature of a prediction error: a predicted shock evoked a response at least as large as an unpredicted one (Figure 4D). We interpret this as a signal of aversive salience, representing the occurrence and intensity of an aversive event regardless of prediction. Because it did not change with reward, the salience it carries is confined to aversive events. Such a signal cannot update an acquired value, which requires an error whose magnitude and direction follow the difference between prediction and outcome. However, it is still debated what OFC neurons represent. In one view they signal expected outcomes and their value;^63,64^ in another they map the structure of the task, in which value is one variable among many.^65^ In either view, the OFC represents expectations about possible outcomes, and the outcomes themselves, rather than the errors that revise them. During the CS+, OFC dopamine rose steadily toward the shock (Figure 3G), a time course that fits a representation of what is expected and when.

BLA dopamine increased with both shock intensity and sucrose concentration (Figure 2C). We interpret this as a valence-independent salience signal, as proposed for VTA dopamine neurons projecting there^44,45^ and reported in the basal amygdala.^46,47^ The BLA is central to fear memory, where cue–outcome associations form,^33–35^ and dopamine receptors are required for conditioned fear and for amygdala neurons to acquire CS responses.^66–68^ Accordingly, a signal that stays strong at the shock while growing at the cue may support the plasticity linking the two events. It has been reported that silencing these axons at the shock weakens fear memory,^69^ and that enhancing the dopamine neurons activated by a threat cue restores discrimination once fear has generalized.^70^ However, for BLA dopamine the possibility of prediction error coding had been only partly excluded, because omission was examined without unpredicted trials.^44^ Placing all three conditions in one session with the contingency intact, we found neither attenuation at a predicted shock nor reversal at omission (Figure 4D). These results suggest a salience signal, not a prediction error.

Beyond the CSs and the shock, dopamine signals were accounted for by head entries, rewards, lever presses, and movement, in proportions that differed between regions (Figure 5C). Specifically, the shock dominated in the OFC and BLA, whereas the NAc divided its signal among the cue, reward-related actions, and movement. Such multiplexing has been described in single VTA dopamine neurons and in subpopulations specialized for particular variables,^24,25^ and in the striatum the mixture differs between axons and between subregions.^71,72^ By the end of conditioning, the share of the CS+ was nearly equal across regions. Thus, the three regions represented the cue in common and the outcome differently. In a reward task, dopamine neurons specialized for non-reward variables were found to be arranged topographically within the VTA, and each target was predicted to receive reward together with only a subset of the other variables.^24^ In that study, the shared signal was the response to reward. Therefore, shared information across brain regions may depend on the valence of the outcome or related context. Our targets differed both in position within the VTA (Figure 1F) and in the composition of their signals at the level of release.

Decoders trained on the CS responses of all three regions classified CS+ and CS− trials more accurately than decoders trained on any one region (Figures 6B and 6C). To ask whether each region contributed, we shuffled the responses of one region across trials. In data from mice not used for training, shuffling the responses of any one of the three regions reduced decoding accuracy (Figures 6D and 6E). If the three signals had carried the same information, shuffling one region would not have decreased accuracy. By the end of conditioning, all three regions assigned a similar weight to the cue, but they represented it differently: in direction, in relation to prediction, and in the events they carried alongside the cue. In other words, the three signals are complementary rather than copies of one another. Furthermore, the region that accuracy depended on shifted with learning, from the NAc on Day 1 to the BLA on Day 3 (Figure 6D), suggesting that the error signal carries most of the unique information early and the salience signals later.

Taken together, fear learning appears to rely not on a single dopamine signal, but on multiple signals differentiated by their anatomical targets. A signal that updates a stored value and one that conveys the magnitude of an event as it occurs serve different purposes. Our recordings suggest that these two roles are assigned to different targets. Salience itself took two forms, one confined to aversive events in the OFC and one valence-independent in the BLA. Therefore, the information about a threat is distributed across complementary signals.

### Limitations of the study

First, our recordings are correlational. Although VTA dopamine axons can be inhibited in one target at a defined moment of a trial,^47^ we manipulated dopamine neither in individual targets nor in VTA subpopulations defined by their projection target, so we cannot establish which of the three signals is required for fear learning. The decoding analysis shows that information about the cues is present in the signals; whether downstream circuits use it lies outside the scope of this study. Second, we recorded from a limited part of the NAc (Figure S1B), and other subregions may represent different information, differing both in the direction of their response to aversive stimuli^37^ and in the size of their response to the omission of an expected shock.^59^ Third, GRAB-DA2m is a second-generation sensor and gives smaller fluorescence changes than later sensors of the same family,^49^ so the amplitudes we report may underestimate actual release.

## Supporting information

Table S1. Statistical details for Figures 1-6

Table S2. Statistical details for Figures S2-S9

Video S1. Dopamine dynamics on conditioning day 1

Video S2. Dopamine dynamics on conditioning day 5

## Resource availability

### Lead contact

Requests for further information and resources should be directed to and will be fulfilled by the lead contact, Takatoshi Hikida.

### Materials availability

This study did not generate new unique reagents.

### Data and code availability

The fiber photometry and behavioral data, the analysis code, and any additional information required to reanalyze the data reported in this paper are available from the lead contact upon request.

## Acknowledgments

This work was supported by JSPS KAKENHI (JP22H01105, JP26K01697, JP26K00583, JP26K02461, and JP26K22216 to T.O.; JP25K02547 to T.H.; JP21K15210 and JP26K10276 to T.M.; JP24KJ1653 to K.U.; JP24KJ1644 to R.I.; JP23KJ1517 to Y.M.; and JP25KJ1731 to Y.O.), AMED (JP22gm6510012 and JP24wm0625111 to T.O.; JP21wm0425010, JP21gm1510006, and JP25wm0625322 to T.H.), JST SPRING (JPMJSP2138 to T.S.), JST CREST (JPMJCR22P6 to T.O.), the Takeda Science Foundation (to T.O. and T.H.), the Salt Science Research Foundation (No. 2026C5 to T.H.), the SENSHIN Medical Research Foundation (to T.H.), and the Inamori Foundation (to T.O.). Illustrations of mice in Figures 2A, 2B, 2E, 3A, 4A, S6B, S7A, and S8A were created in BioRender.

## Author contributions

Conceptualization: T.O., K.U., and T.H.; Formal analysis: T.O. and K.U.; Funding acquisition: T.O., T.H., K.U., Y.M., Y.O., T.S., and T.M.; Investigation: T.O., K.U., R.I., M.N., Y.M., Y.O., and T.S.; Methodology: T.O., M.N., and T.M.; Supervision: T.O. and T.H.; Visualization: T.O. and K.U.; Writing – original draft: T.O. and K.U.; Writing – review & editing: T.O., T.M., and T.H.

## Declaration of generative AI and AI-assisted technologies in the manuscript preparation process

During the preparation of this work, the authors used Claude (Anthropic) in order to draft and edit the text of the manuscript. After using this tool, the authors reviewed and edited the content as needed and take full responsibility for the content of the publication.

## STAR Methods

### Key resources table

#### REAGENT or RESOURCE

| **REAGENT or RESOURCE** | **SOURCE** | **IDENTIFIER** |
|---|---|---|
| **Antibodies** |  |  |
| Mouse monoclonal anti-tyrosine hydroxylase (clone 2/40/15) | Millipore (Chemicon) | Cat# MAB5280; RRID:AB_2201526 |
| Goat anti-mouse IgG (H+L) highly cross-adsorbed, Alexa Fluor 488 | Invitrogen (Thermo Fisher Scientific) | Cat# A11029; RRID:AB_2534088 |
| GFP polyclonal antibody, Alexa Fluor 488 (rabbit; axonal labeling of Figure 1A and real-time place preference test) | Thermo Fisher Scientific | Cat# A-21311; RRID:AB_221477 |
| Rabbit polyclonal anti-tyrosine hydroxylase (CTb sections, Figure 1) | Calbiochem (Merck Millipore) | Cat# 657012 |
| Goat anti-rabbit IgG (H+L) cross-adsorbed, Alexa Fluor 405 (CTb sections, Figure 1) | Invitrogen (Thermo Fisher Scientific) | Cat# A31556; RRID:AB_221605 |
| **Bacterial and virus strains** |  |  |
| AAV9-hSyn-GRAB-DA2m (pAAV-hsyn-GRAB-DA2m) | Addgene | Addgene viral prep # 140553-AAV9; RRID:Addgene_140553 |
| AAV5-hSyn-mCherry (pAAV-hSyn-mCherry) | Addgene | Addgene viral prep # 114472-AAV5; RRID:Addgene_114472 |
| AAV5-hSyn-FLEX-ChrimsonR-tdTomato (pAAV-Syn-FLEX-rc[ChrimsonR-tdTomato]) | Addgene | Addgene viral prep # 62723-AAV5; RRID:Addgene_62723 |
| AAV5-hSyn-DIO-hM4Di-mCherry (pAAV-hSyn-DIO-hM4Di-mCherry) | Addgene | Addgene viral prep # 44362-AAV5; RRID:Addgene_44362 |
| AAV5-pCAG-FLEX-EGFP-WPRE (pCAG-FLEX-EGFP-WPRE) | Addgene | Addgene viral prep # 51502-AAV5; RRID:Addgene_51502 |
| AAV9-FLEX-tdTomato (pAAV-FLEX-tdTomato) | Addgene | Addgene viral prep # 28306-AAV9; RRID:Addgene_28306 |
| AAV5-EF1a-DIO-hChR2(H134R)-EYFP (pAAV-EF1a-double floxed-hChR2(H134R)-EYFP-WPRE-HGHpA; real-time place preference test) | Addgene | Addgene viral prep # 20298-AAV5; RRID:Addgene_20298 |
| AAV5-EF1a-DIO-EYFP (pAAV-Ef1a-DIO EYFP; real-time place preference test, control) | Addgene | Addgene viral prep # 27056-AAV5; RRID:Addgene_27056 |
| **Chemicals, peptides, and recombinant proteins** |  |  |
| JHU37160 dihydrochloride | Hello Bio | Cat# HB6261 |
| Cholera toxin subunit B, Alexa Fluor 488 conjugate | Invitrogen | Cat# C34775 |
| Cholera toxin subunit B, Alexa Fluor 555 conjugate | Invitrogen | Cat# C34776 |
| Cholera toxin subunit B, Alexa Fluor 647 conjugate | Invitrogen | Cat# C34778 |
| Mounting medium with DAPI (Fluoroshield) | Abcam | Cat# ab104139 |
| Super-Bond (dental adhesive resin), mixing set | Sun Medical | Cat# 204610557 |
| Unifast Trad (self-curing acrylic resin) | GC | N/A |
| **Experimental models: Organisms/strains** |  |  |
| Mouse: C57BL/6JJcl | CLEA Japan | RRID:IMSR_JCL:JCL:MIN-0003 |
| Mouse: DAT-cre (Slc6a3), on a C57BL/6JJcl background | The Jackson Laboratory | RRID:IMSR_JAX:006660 |
| **Software and algorithms** |  |  |
| MED-PC | Med Associates | RRID:SCR_012156 |
| Doric Neuroscience Studio v6.1.2.0 | Doric Lenses | RRID:SCR_018569 |
| EthoVision XT 16.0.1536 | Noldus | RRID:SCR_000441 |
| MATLAB R2024b | MathWorks | RRID:SCR_001622 |
| GraphPad Prism 11.1 | GraphPad Software | RRID:SCR_002798 |
| ImageJ | NIH | RRID:SCR_003070 |
| Python 3.13.2 and 3.11.16; SciPy 1.16.0 and 1.17.1 | — | RRID:SCR_008394 (Python); RRID:SCR_008058 (SciPy) |
| scikit-learn 1.7.1 (Figure 6) and 1.9.1 (Figure S3E) | — | RRID:SCR_002577 |
| Encoding model code | Engelhard et al.<sup>24</sup> | https://github.com/benengx/encodingmodel |
| **Other** |  |  |
| Fiber photometry system, rotary bundle-imaging (RBFMC) | Doric Lenses | Cat# RBFMC |
| Optical fiber cannulas (200-µm core, NA 0.39; 3, 4, and 5.5 mm) | RWD Life Science | Cat# R-FOC-BL200C-39NA |
| Nanoject III | Drummond Scientific | Cat# 3-000-207 |
| Confocal microscope LSM 800 (Figure 1D) | Zeiss | Cat# LSM 800 |
| Fluorescence microscope BZ-X800 | Keyence | Cat# BZ-X800 |
| Operant chambers and programmable tone generator (ANL-926) | Med Associates | Cat# ENV-307W-CT (chamber); Cat# ANL-926 (tone generator) |

## Experimental model and study participant details

### Mice

All animal procedures were approved by the Animal Experimental Committee of the Institute for Protein Research, The University of Osaka (29-02-1 and R04-01-2), and the experiments with recombinant viruses by the Institutional Safety Committee on Recombinant DNA Experiments of The University of Osaka. We used male C57BL/6J mice (C57BL/6JJcl; CLEA Japan), DAT-cre mice of both sexes (Slc6a3; The Jackson Laboratory) on a C57BL/6JJcl background,^73^ and Cre-negative male mice from the DAT-cre colony. Mice were housed in a temperature-controlled room (24 °C) under a 12-h light/dark cycle, in groups before surgery and individually after surgery, with free access to tap water and chow (Labo MR Stock; Nosan) except during food restriction; recovery gel (DietGel 76A; ClearH2O) was given immediately after surgery.

Seven DAT-cre mice (2 males and 5 females) were used for optogenetic stimulation (Figure 1) and four DAT-cre mice (3 males and 1 female) expressing tdTomato without ChrimsonR as controls (Figures S2A and S2B), 10 male C57BL/6J mice for the foot-shock and reward sessions (Figure 2), 12 male mice for fear conditioning with lever pressing (10 C57BL/6J mice and 2 Cre-negative mice from the DAT-cre colony; Figures 3, 5, and 6), eight DAT-cre mice (3 males and 5 females) for chemogenetic inhibition (Figure S6), six male C57BL/6J mice for retrograde tracing (Figure 1), one male DAT-cre mouse for axonal labeling (Figure 1), and 25 DAT-cre mice (2 males and 23 females) for the real-time place preference test (Figure 2). The shock-omission test (Figure 4) used seven mice: five male C57BL/6J mice from the same surgical cohort as the mice in Figure 2, and one male and one female DAT-cre mouse from the cohort of Figure S6.

Mice were 9–15 weeks old at surgery (9–17 weeks in the real-time place preference test). For lever-press training, food restriction began 3 days before the first training session, with a target body weight of 85-90% of the free-feeding weight.

## Method details

### Viral vectors

AAV9-hSyn-GRAB-DA2m (Addgene 140553-AAV9; 2.3– 2.5 × 10^13 gc/ml),^51^ AAV5-hSyn-mCherry (Addgene 114472-AAV5; 2.3 × 10^13 gc/ml), AAV5-hSyn-FLEX-ChrimsonR-tdTomato (pAAV-Syn-FLEX-rc[ChrimsonR-tdTomato]; Addgene 62723-AAV5; 2 × 10^13 gc/ml),^52^ AAV5-hSyn-DIO-hM4Di-mCherry (Addgene 44362-AAV5; 1.0 × 10^13 gc/ml),^53^ AAV9-FLEX-tdTomato (pAAV-FLEX-tdTomato; Addgene 28306-AAV9), AAV5-pCAG-FLEX-EGFP-WPRE (Addgene 51502-AAV5; 1.1 × 10^13 gc/ml), AAV5-EF1a-DIO-hChR2(H134R)-EYFP (pAAV-EF1a-double floxed-hChR2(H134R)-EYFP-WPRE-HGHpA; Addgene 20298-AAV5; >1.7 × 10^13 gc/ml), and AAV5-EF1a-DIO-EYFP (pAAV-Ef1a-DIO EYFP; Addgene 27056-AAV5; >1.3 × 10^13 gc/ml) were obtained from Addgene.

### Stereotaxic surgery

Mice were anesthetized with isoflurane (3% for induction and 1–1.5% for maintenance) and fixed in a stereotaxic frame on a heating pad. The skull was exposed and leveled so that bregma and lambda differed by no more than 0.1 mm in height. Target coordinates were determined with reference to a mouse brain atlas.^74^ Viruses were injected through a glass capillary filled with mineral oil and attached to a nanoliter injector (Nanoject III; Drummond Scientific). The capillary was lowered to 0.1 mm below the target and held for 1 min, then raised to the target and held for another 1 min. Viruses were injected at 2 nl/s, and the capillary was left in place for 4–5 min after injection.

For dopamine recording in all experiments, a mixture of AAV9-hSyn-GRAB-DA2m and AAV5-hSyn-mCherry (8:1) was injected (450 nl per site) into the OFC (AP +2.4, ML 2.1, DV −1.85 mm from bregma), the NAc core (AP +1.4, ML 1.15, DV −3.4 mm), and the BLA (AP −1.5, ML 3.2, DV −4.4 mm). The OFC and BLA were targeted in one hemisphere and the NAc in the other; in the mice of Figures 3, 5, and 6, the sides were alternated between mice. Optical fibers (200-µm core, NA 0.39; RWD Life Science) 3, 4, and 5.5 mm long were implanted above the OFC (DV −1.65 mm), NAc core (DV −3.2 or −3.3 mm), and BLA (DV −4.1 mm), respectively.

For optogenetic stimulation, AAV5-hSyn-FLEX-ChrimsonR-tdTomato was injected bilaterally into the VTA of DAT-cre mice (450 nl per side; AP −3.3, ML ±0.4, DV −4.5 mm), and a 5.5-mm fiber was implanted over the midline of the VTA, inserted at an angle of 6° or 10° from the vertical. The control mice of Figures S2A and S2B received AAV9-FLEX-tdTomato instead (400 nl per side; same coordinates), with the sensor virus (450 nl per site) and fibers as in the mice of Figure 1. For chemogenetic inhibition, AAV5-hSyn-DIO-hM4Di-mCherry was injected bilaterally into the VTA of DAT-cre mice (200 nl per side; same coordinates).

For the real-time place preference test, AAV5-EF1a-DIO-hChR2(H134R)-EYFP or, in control mice, AAV5-EF1a-DIO-EYFP was injected bilaterally into the VTA of DAT-cre mice (450 nl per side; AP −3.3, ML ±0.4, DV −4.5 mm), and optical fibers (200-µm core, NA 0.39) were implanted bilaterally in one region per mouse: 3-mm fibers above the OFC (AP +2.4, ML ±2.1, DV −1.65 mm), 4-mm fibers above the NAc core (AP +1.1, ML ±1.25, DV −3.1 mm), or 5-mm fibers above the BLA (AP −1.5, ML ±3.2, DV −3.75 mm); two control mice had fibers in each of the three regions. These mice were tested at least 6 weeks after surgery.

Fibers were fixed to the skull with dental adhesive resin (Super-Bond; Sun Medical) and dental cement (Unifast Trad; GC), with two or three anchor screws. After surgery, mice were given a recovery gel. All experiments began at least 2 weeks after surgery.

### Fiber photometry recording

Fluorescence was recorded from the three fibers simultaneously with a camera-based, multi-fiber implementation^48^ of fiber photometry^75^ (Doric Lenses). In the experiments of Figures 2–6 and S6, the LEDs were turned on in turn, 27.8 ms apart and for 25.8 ms each, and one camera frame was taken during each illumination, giving about 12 frames per second for the 470- and 560-nm channels. In the experiment of Figure 1, only 470-nm excitation was analyzed, at about 10 frames per second. The LED power, measured at the tip of the patch cord, was 50 and 30 µW at 470 and 560 nm, respectively, in the experiments of Figures 2–6 and S6, and 30 µW in the experiment of Figure 1. A TTL signal from MED-PC, turned on at the start of each behavioral session, was recorded by the photometry system to align the two recordings.

### Optogenetic stimulation (Figure 1)

Laser light (638 nm) was delivered through the VTA fiber in 1-s trains of 10-ms pulses at 5, 10, 20, or 50 Hz under the control of MED-PC. Each session contained 80 trains (20 per frequency) in random order, separated by intervals of 10, 15, or 20 s. The laser power, measured at the tip of the patch cord, was 5 mW.

### Real-time place preference test (Figure 2)

The apparatus consisted of two chambers (20 cm wide, 19 cm deep, and 30 cm high), one with striped and one with dotted walls, connected by a corridor (7 cm wide, 20 cm deep, and 30 cm high), and was placed in a sound-attenuating box. The mouse was tracked in real time from a camera above the apparatus with EthoVision XT, which located the mouse by the center of its body contour, measured the time spent in each chamber, and switched the laser on while the mouse was in the Laser-ON chamber. Laser light (450 nm; 10-ms pulses at 20 Hz; 10 mW at the fiber tip) was delivered through a laser driver controlled by Doric Neuroscience Studio (Doric Lenses) and patch cords connected through a rotary joint above the apparatus. The test lasted 5 consecutive days. On the first day (pre-test), the mice explored the apparatus for 15 min without stimulation, and the Laser-ON chamber was then assigned for each mouse so as to counterbalance the preference in the pre-test. On the next 3 days (conditioning Days 1–3), the mice explored the apparatus for 30 min with stimulation whenever they were in the Laser-ON chamber. On the last day (post-test), they explored the apparatus for 15 min without stimulation. The distance moved and the mean velocity of the center point in each session were also exported from EthoVision XT (Figure S4).

### Behavioral apparatus

Behavioral experiments were run in operant chambers controlled by MED-PC (Med Associates). Tones were produced by a programmable tone generator (ANL-926) at 75 dB with rise and fall times of 5 ms. The conditioned stimuli were a train of 4-kHz tone pips (5 pips per second) and a continuous 10-kHz tone, each lasting 10 s; the unconditioned stimulus was a 2-s foot shock (0.35 mA) that began at the end of the CS. Sessions were video-recorded at about 10 frames per second.

### Fear conditioning with lever pressing (Figures 3, 5, and 6)

Food-restricted mice were first trained to press a lever for a liquid reward (sweetened condensed milk (Morinaga) diluted 1:4, delivered by opening a valve for 0.3 s) on a fixed-ratio 1 schedule and then on a variable-interval 30-s schedule (up to 30 rewards per session). Each stage continued until the mouse earned 30 rewards within 30 min, which took 2–3 days, and the variable-interval stage was then repeated with the patch cord attached until the same criterion was met. During conditioning, lever presses continued to be rewarded on the variable-interval 30-s schedule (intervals of 20–40 s). Each session contained 10 CS+ and 10 CS− trials with intertrial intervals of 110–230 s. On Day 0 no shock was delivered; on Days 1–5 every CS+ was followed by the US and no CS− was. The assignment of the two tones to CS+ and CS− was counterbalanced across mice.

### Foot-shock and reward sessions (Figure 2)

In the shock session, 2-s foot shocks of 0.2, 0.6, and 1.0 mA (five each) were delivered every 2 min in an order common to all mice (1.0, 0.2, 0.6, 0.2, 0.6, 1.0, 0.6, 1.0, 0.2, 0.6, 0.2, 1.0, 1.0, 0.6, and 0.2 mA). In the reward session, water, 5% sucrose, and 10% sucrose were delivered from a single spout formed by three tubes. One solution became available after a variable interval (10–20 s) and was delivered at the first lick, for 20 trials per solution. The solutions were presented in 20 blocks of three trials, each block containing the three solutions once, so that the same solution was rarely presented on consecutive trials. Before the analyzed shock session, the mice had received one shock session with five intensities (0.2–1.0 mA).

### Chemogenetic inhibition (Figure S6)

JHU37160 dihydrochloride (JHU60; Hello Bio; 0.3 mg/kg in saline)^54^ or vehicle (saline) was injected intraperitoneally 30 min before the session. Mice first received two US-only sessions (five shocks at 2-min intervals) 2 days apart, one with each injection. They were then fear-conditioned without drug for 6 days with CS+ only (10 trials per session); there was no lever and no CS−. Finally, they were tested in two CS+–US sessions on 2 days, one with each injection. The order of the sessions was counterbalanced across mice.

### Shock omission and unpredicted shock (Figure 4)

The five C57BL/6J mice were conditioned in daily sessions of 10 trials with no lever and no CS−; CS+ was presented alone on Day 0 and followed by the US on Days 1–5. After conditioning, the mice were tested in sessions containing both omission and unpredicted-shock trials (Figure 4), then omission trials only (Figure S7), and then unpredicted-shock trials only (Figure S8). The two DAT-cre mice expressed hM4Di in VTA dopamine neurons and were tested after the chemogenetic experiment (Figure S6), with no injection on the test day. The test session contained 30 trials: 20 CS+–US trials, 5 omission trials (CS+ without the US) and 5 unpredicted-shock trials (US without CS+). The trials were given in the order CS+–US, CS+–US, omission, CS+–US, CS+–US, unpredicted shock, repeated five times, with intertrial intervals of 110–230 s. Because only one CS was used, CS+ is labeled CS in Figure 4.

### Retrograde tracing (Figure 1)

Cholera toxin subunit B (CTb) conjugated to Alexa Fluor 488, 555, or 647 (Invitrogen C34775, C34776, and C34778; 1.5% in PBS, 300 nl per site) was used for retrograde tracing.^76^ The three conjugates were injected on the same day into the OFC, NAc, and amygdala of the same hemisphere, at the coordinates used for the sensor virus and through a glass capillary as described above; the conjugate assigned to each region varied between mice. The injection into the amygdala spread from the BLA into the central amygdala, and we therefore refer to this site as the amygdala (AMY). Mice were perfused 10 days after injection, and the brains were processed as described under Histology, except that tyrosine hydroxylase was stained with a rabbit polyclonal primary antibody (1:1,000) and a goat anti-rabbit secondary antibody conjugated to Alexa Fluor 405 (1:1,000), and the sections were coverslipped without DAPI.

VTA sections were imaged with a confocal microscope (LSM 800; Zeiss) using a ×10 objective (Plan-Apochromat, NA 0.45) and the injection sites with a ×4 objective (PlanApo, NA 0.20). Eight to 16 sections from AP −2.45 to −4.23 mm were analyzed in each mouse, and the AP level of each section was determined with reference to the atlas.^74^ Within the VTA, whose borders were drawn manually, CTb-labeled neurons and TH-positive neurons were identified by eye and counted manually in ImageJ (Cell Counter plugin) under blinded conditions.

### Axonal labeling (Figure 1)

AAV5-pCAG-FLEX-EGFP-WPRE was injected bilaterally into the VTA of one DAT-cre mouse at AP −3.10 and ML ±0.50 mm from bregma and DV −4.50 mm from the brain surface (450 nl per side at 5 nl/s, with the capillary left in place for 5 min after injection). The mouse was perfused at least 2 weeks after injection, and the brain was processed as described under Histology.

### Histology

Mice were perfused with 4% paraformaldehyde (Nacalai), and the brains were post-fixed in 4% paraformaldehyde, cryoprotected in 30% sucrose, and cut into 40-µm sections on a cryostat. Free-floating sections were washed in PBS (three times for 5 min), blocked for 1 h at room temperature in PBS containing 0.3% Triton X-100 and 5% normal goat serum, and incubated overnight at 4 °C with a primary antibody against tyrosine hydroxylase (mouse monoclonal, clone 2/40/15; 1:1,000) in the same solution. After washing, sections were incubated for 2 h at room temperature with a goat anti-mouse secondary antibody conjugated to Alexa Fluor 488 (1:1,000) in PBS containing 0.3% Triton X-100 and 0.5% normal goat serum, washed again, and coverslipped with mounting medium containing DAPI (Fluoroshield; Abcam). Images were acquired with a fluorescence microscope (BZ-X800; Keyence) using a ×10 objective (PlanApo, NA 0.45) unless otherwise noted. For the axonal labeling of Figure 1A and for the real-time place preference test, sections were instead incubated overnight with an Alexa Fluor 488-conjugated anti-GFP antibody (rabbit polyclonal; Thermo Fisher Scientific; 1:1000) to visualize ChR2-EYFP or EYFP, and the expression in the VTA. For the real-time place preference test, the positions of the fiber tips were determined with reference to a mouse brain atlas.

## Quantification and statistical analysis

### Fiber photometry data analysis

#### Signal processing (Figure 1)

In the optogenetic experiment, fluorescence excited at 470 nm was acquired at about 10 Hz and analyzed. Frames after the TTL pulse marking session onset were used. ΔF/F (%) was computed as 100 × (F − F0)/ F0, where F0 was the 60-s moving median, and was z-scored over the recording. For each laser stimulation (1 s at 5, 10, 20, or 50 Hz; 20 trials per frequency), time 0 was set to the 470-nm frame closest to the stimulation time recorded by MED-PC, and the signal from −5 to +20 s was extracted. For each mouse, region, and frequency, the signal was averaged over the 20 trials, and the mean from −3.0 to 0 s was subtracted. From the trace from 0 to 10 s after stimulation onset we computed the peak z-score, the time of the peak, the mean z-score from 0 to 1.0 s, and the area of the positive part of the trace (trapezoidal rule). The half-decay point was the first sample after the peak at which the signal had fallen to half of the peak or below; we report the z-score at that sample and its time from stimulation onset. Baseline values of the peak, the mean, and the positive area were computed in the same way from −1.0 to 0 s relative to stimulation onset for each frequency and averaged over the four frequencies.

#### Signal processing (Figures 2–6, S3, and S5–S9)

In the foot-shock and reward, fear-conditioning, chemogenetic, and shock-omission experiments, GRAB-DA2m fluorescence (470-nm excitation) and mCherry fluorescence as a red reference signal (560-nm excitation) were acquired from each fiber at about 12 Hz per channel. For each fiber and channel, ΔF/F was computed as (F − F0)/F0, where F0 was the 90-s moving median of the fluorescence. The red ΔF/F was subtracted from the green ΔF/F to remove fluctuations common to both channels. For Figures 2–6, the difference was z-scored over the entire recording; for Figure S6, it was expressed as ΔF/F (%). Behavioral event times recorded by MED-PC were aligned to the photometry recording by a TTL pulse at session onset. Signals were aligned to shock onset or to the first lick after a solution became available, at which the solution was delivered (Figure 2); to CS onset, or to 10 s before the shock on unpredicted-shock trials (Figures 3 and 4); or to US onset in the US-only sessions and to CS+ onset in the CS+–US sessions (Figure S6). The mean signal before the aligned time, from −5 to 0 s or from −1 to 0 s, was subtracted as the baseline. Responses were the mean signal from 0 to 2 s after shock onset or the first lick (Figure 2) or after US onset (US-only sessions in Figure S6), and from 0 to 10 s (CS response) and from 10 to 12 s (US response) after the aligned time (Figures 3, 4, and S6). Responses after the number of licks was regressed out are shown in Figure S3B.

#### Behavior during fear conditioning (Figure 3)

Lever presses were counted in the 10 s before CS onset (BL) and during the CS (0–10 s). The suppression ratio was (BL − CS)/(BL + CS),^77^ computed from the counts summed over the 10 trials of each CS type; it was undefined for one mouse on Day 1 (CS+ trials), in which no press occurred in either window. Press rates were expressed per minute (count in the 10-s window × 6). Freezing was scored automatically from video with EthoVision XT (Noldus) at 10 Hz as the inactive activity state, which in the exported data corresponded to periods in which the pixel change stayed below 0.05% for at least 1.0 s. Freezing probability was the fraction of samples scored as freezing in each window, or, for time courses, the fraction of trials scored as freezing at each 0.1-s time point (the sample nearest to that time), and lever-press probability the fraction of trials with at least one press in each 1-s bin.

### Encoding model

We used an encoding model based on that of Engelhard et al.^24^ to estimate how much each task or behavioral event contributed to the dopamine signal (Figure 5). The z-scored signal of each session (one mouse, day, and region) was modeled without further baseline correction on a uniform 10-Hz grid, onto which the photometry signal and the behavioral variables were interpolated from their timestamps. The predictors were CS+ and CS− (10-s boxcars from CS onset), the US (a 2-s boxcar starting 10 s after CS+ onset; absent on Day 0), unrewarded lever presses, rewarded head entries, and unrewarded head entries (point events; Lever, Reward, and HE in Figure 5), and motor activity (Activity; pixel change in the video). Each event predictor was convolved with seven cubic B-spline basis functions (7 degrees of freedom) spanning 0 to 2 s after onset for the CSs, 0 to 6 s for the US, and −1.5 to +1.5 s for lever presses and head entries. Motor activity entered without a temporal kernel as a polynomial of degree 1, 2, or 3, with the degree chosen to maximize the cross-validated fit. Rewarded lever presses (about 1 s before rewarded head entries) and freezing were not modeled separately, and are therefore absorbed into the contributions of Reward and Activity, respectively. Weights and a constant term were estimated by least squares without regularization.

For cross-validation, predictors were constructed on the continuous session and the session was then divided into 20 blocks, each from 10 s before one CS onset to 10 s before the next; the first and last 45 s of the recording were excluded. The blocks were assigned to five folds so that each fold contained two CS+ and two CS− trials, and fivefold cross-validation was repeated five times with different assignments. The cross-validated fit, R^2^_CV, was the squared Pearson correlation between the recorded signal and the prediction for the held-out blocks. The contribution of predictor i, ΔR^2^_i, was the decrease in R^2^_CV when the weights of that predictor in the full model were set to zero without refitting. The relative contribution was ΔR^2^_i/R^2^_CV truncated to the range 0 to 1 and normalized to sum to 1 over the predictors; it was computed in each repeat and averaged over the five repeats. A similar measure, the proportional change in R^2^ when a predictor is removed from the model, has been used to quantify the contributions of behavioral variables to dopamine signals.^78^ Negative ΔR^2^ values were set to 0. Models were fitted in MATLAB R2024b.

To compare the pattern of contributions between regions (Figure 5), the ΔR^2^ values of the seven predictors of each fit (one mouse, day, and region; Days 1–5; 174 fits) were z-scored for each predictor across the fits and subjected to principal component analysis.

### Decoding analysis

For each trial, the CS response of each region was the mean signal from 0 to 10 s after CS onset minus the mean from −5 to 0 s, on a 10-Hz grid. Logistic regression decoders with an L2 penalty (scikit-learn LogisticRegression, lbfgs solver) were trained to classify CS+ versus CS− trials from these responses. The responses were standardized with the mean and SD of the training trials, and the inverse regularization strength C was chosen from seven values between 10^−3 and 10^3 by 10-fold cross-validation within the training set. To compare decoders using all three regions, each single region, and each pair of regions (Figures 6B and 6C), the trials of all mice recorded on each day were pooled (12 mice on Days 0–4 and 10 mice on Day 5; 10 CS+ and 10 CS− trials per mouse). In each of 100 repetitions per day, the trials were randomly divided into a training set (80%) and a test set (20%), and all decoders were trained and tested on the same randomly selected one-third of the training and test trials. The accuracy of each mouse was the number of correct predictions for its test trials divided by the number of its test predictions, pooled over repetitions. To assess the contribution of each region (Figures 6D and 6E), a three-region decoder was trained, for each day and each mouse, on all trials of the other mice recorded on that day and tested on the 20 trials of the mouse not used for training. Its accuracy was measured on the intact trials and on trials in which the responses of one region were permuted across the 20 trials regardless of the CS (1,000 permutations, averaged for each mouse), and the decrease in accuracy was the intact accuracy minus the accuracy with that region shuffled. For Figures 6C and 6E, the accuracy of each mouse was averaged over Days 1–5 (Days 1–4 for the two mice not recorded on Day 5).

### Single-trial decoding of shock intensity and sucrose concentration (Figure S3E)

We used the seven mice of Figure 2 in which all three regions were recorded, and the same sessions. The signal was processed as in Figure 2 but without subtracting a pre-event baseline, and was aligned to shock onset or to the first lick; the first trial of each session was excluded. For each region, dopamine was averaged in 0.5-s windows stepped by 0.25 s, and the window mean was the only feature. The condition (three classes) was decoded with the logistic regression decoder used for Figure 6, trained on six mice and tested on the seventh (leave-one-mouse-out), with the feature standardized using the training mice. Accuracy was the mean across the seven held-out mice, with a 95% CI from 2,000 bootstrap resamples of mice. For each window, the labels were permuted 200 times, within each mouse for shocks and within each combination of mouse and previous solution for sucrose, and a window was marked when the observed accuracy exceeded the 95th percentile of its permutation distribution. Confusion matrices were computed in the same way from the 0–2 s mean. Because the shock order was the same in all mice, we also trained decoders without dopamine: on the condition of the previous trial alone (shocks) and on the number of licks from 0 to 2 s alone (sucrose), which reached accuracies of 0.571 and 0.550.

### Statistics

The mouse was the unit of analysis in all tests except the comparison of the positions of CTb-labeled neurons (Figure 1), in which the neuron was the unit. Unless stated otherwise, data are presented as mean ± SEM across mice after averaging trials within each mouse. The statistical tests used for each analysis are given in the figure legends. ANOVAs and mixed-effects analyses were followed by Tukey’s test over all pairs of conditions; the remaining comparisons, which do not follow an all-pairs ANOVA, were adjusted by the Holm–Šídák method. Post hoc results are reported regardless of the result of the omnibus test. Differences were considered significant at p < 0.05 (adjusted p where a correction was applied). All pairs are given in Tables S1 and S2; the figures mark the comparisons named in the legends. ANOVAs, mixed-effects analyses, post hoc tests, and t-tests were calculated in GraphPad Prism 11.1. Wilcoxon tests were calculated in MATLAB R2024b (GLM analyses in Figure 5) and in Python (Decoding analyses in Figure 6). The remaining tests were calculated in Python and MATLAB R2024b.

## Supplemental information

**Document S1. Figures S1–S9**.

**Table S1. Statistical details of the analyses in Figures 1–6**.

**Table S2. Statistical details of the analyses in Figures S2– S9**.

**Video S1. Dopamine dynamics in the OFC, NAc, and BLA during the first CS+ trial on conditioning day 1**.

**Video S2. Dopamine dynamics in the OFC, NAc, and BLA during a representative CS+ trial on conditioning day 5**.

## Supplemental table title and legend

**Table S1. Statistical details of the analyses in Figures 1–6. Related to Figures 1–6**.

Excel file with three sheets. Summary: for each statistical test on the data of a main-figure panel, the figure and panel, the variable and the conditions compared, n and sex, the statistical method, the test statistic, the *p* value, the post hoc test, each comparison with its adjusted *p* value, and the significance symbol. Not in figure: tests on data that are not shown in the figures. Notes: for each figure, the source of the values, the definitions of the measures, and the mice used.

**Table S2. Statistical details of the analyses in Figures S2– S9. Related to Figures 1–5**.

Excel file with two sheets. Summary: for each statistical test on the data of a supplemental-figure panel, the figure and panel, the variable and the conditions compared, n and sex, the statistical method, the test statistic, the *p* value, the post hoc test, each comparison with its adjusted *p* value, and the significance symbol. Notes: for each figure, the source of the values, the definitions of the measures, the details of the tests, and the mice used.

## Supplemental video titles and legends

**Video S1. Dopamine dynamics in the OFC, NAc, and BLA during the first CS+ trial on conditioning day 1, related to Figure 3**.

Left, video of a mouse during the first CS+ trial on day 1 of fear conditioning, before it had received any footshock. Right, GRAB-DA2m signals recorded simultaneously from the OFC, NAc, and BLA, drawn up to the current time (black line). Signals are z-scores after subtraction of the red reference channel, with the mean of the 5 s before CS+ onset subtracted. Magenta shading, CS+ (10-s tone); yellow shading, US (2-s footshock). Bottom, freezing epochs (none in this trial). The video was aligned to the photometry and behavioral clock using the house light offset recorded in the video. Played in real time.

**Video S2. Dopamine dynamics in the OFC, NAc, and BLA during a representative CS+ trial on conditioning day 5, related to Figure 3**.

Left, video of the same mouse as in Video S1 during the third CS+ trial on day 5 of fear conditioning. Right, GRAB-DA2m signals recorded simultaneously from the OFC, NAc, and BLA, drawn up to the current time (black line). Signals are z-scores after subtraction of the red reference channel, with the mean of the 5 s before CS+ onset subtracted. Magenta shading, CS+ (10-s tone); yellow shading, US (2-s footshock). Bottom, freezing epochs. The trial was chosen because its freezing during the CS+ and its CS+-evoked dopamine responses in all three regions were close to the median of all day 5 CS+ trials. The video was aligned to the photometry and behavioral clock using footshock-evoked movement. Played in real time.

