## Supplementary material for "Distributed and complementary dopamine signals during fear learning": Document S1. Figures S1-S9

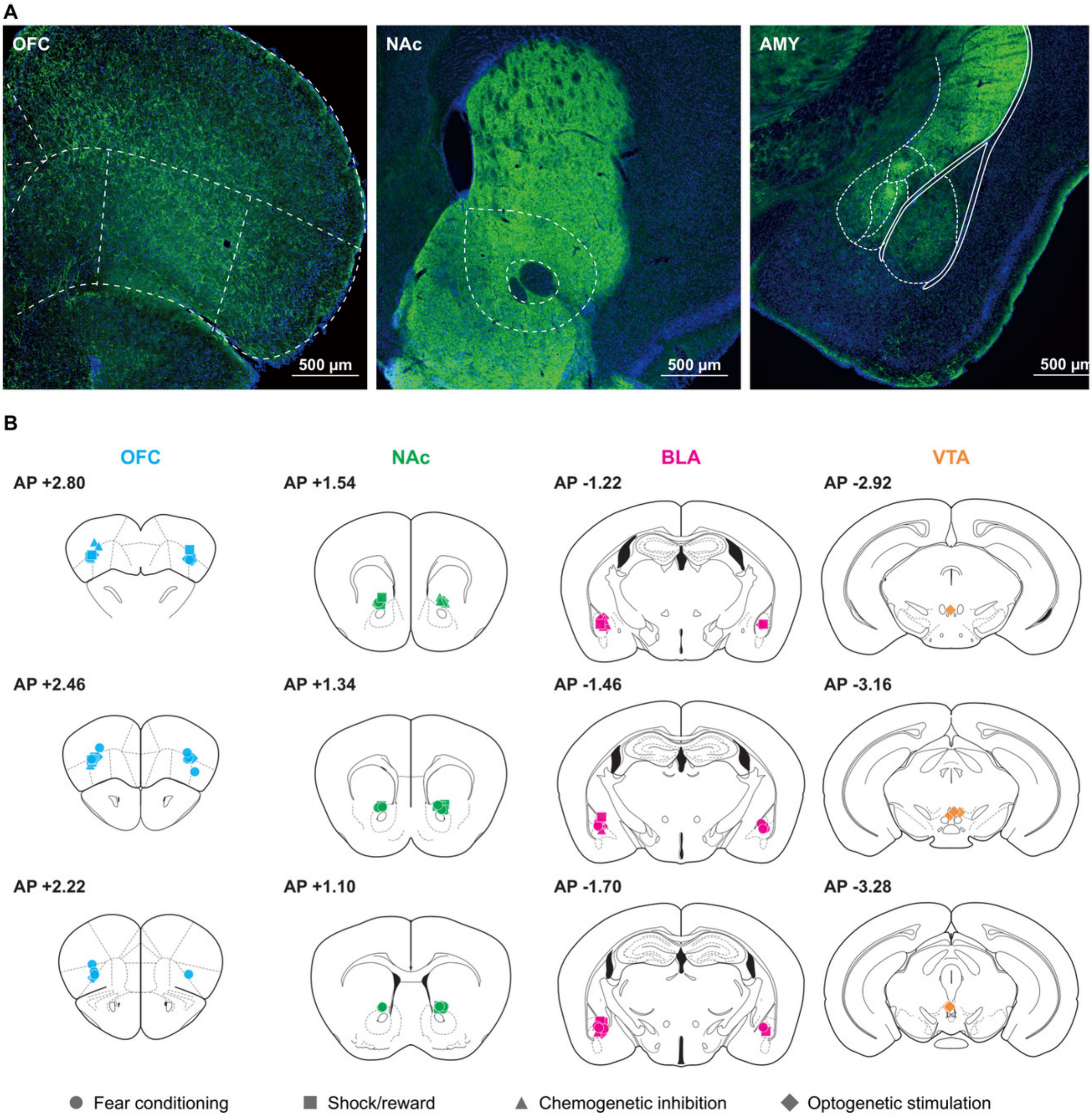


**Figure S1. Tyrosine hydroxylase immunostaining in the OFC, NAc, and amygdala, and locations of optical fiber tips. Related to Figure 1.**

(A) Immunostaining for tyrosine hydroxylase (TH) in coronal sections containing the OFC, NAc, and amygdala (AMY). Green, TH; white lines, borders of brain regions. Scale bars, 500 μm.

(B) Tips of the recording fibers in the OFC, NAc, and BLA of the mice in the fear-conditioning (circles; n = 12 mice), foot-shock and reward (squares; n = 11), chemogenetic-inhibition (triangles; n = 8), and optogenetic-stimulation (diamonds; n = 7) experiments, and tips of the stimulation fibers aimed at the VTA in the optogenetic-stimulation experiment. Each tip was located on histological sections and plotted on the nearest of three coronal sections of the mouse brain atlas[S1] for each region. AP, anteroposterior distance from bregma (mm). Only the mice and regions included in the analyses are shown. The squares include one mouse used only in the shock-omission test (Figure 4), and two of the mice shown as triangles were also used in that test. All amygdala tips were in the basolateral amygdala.

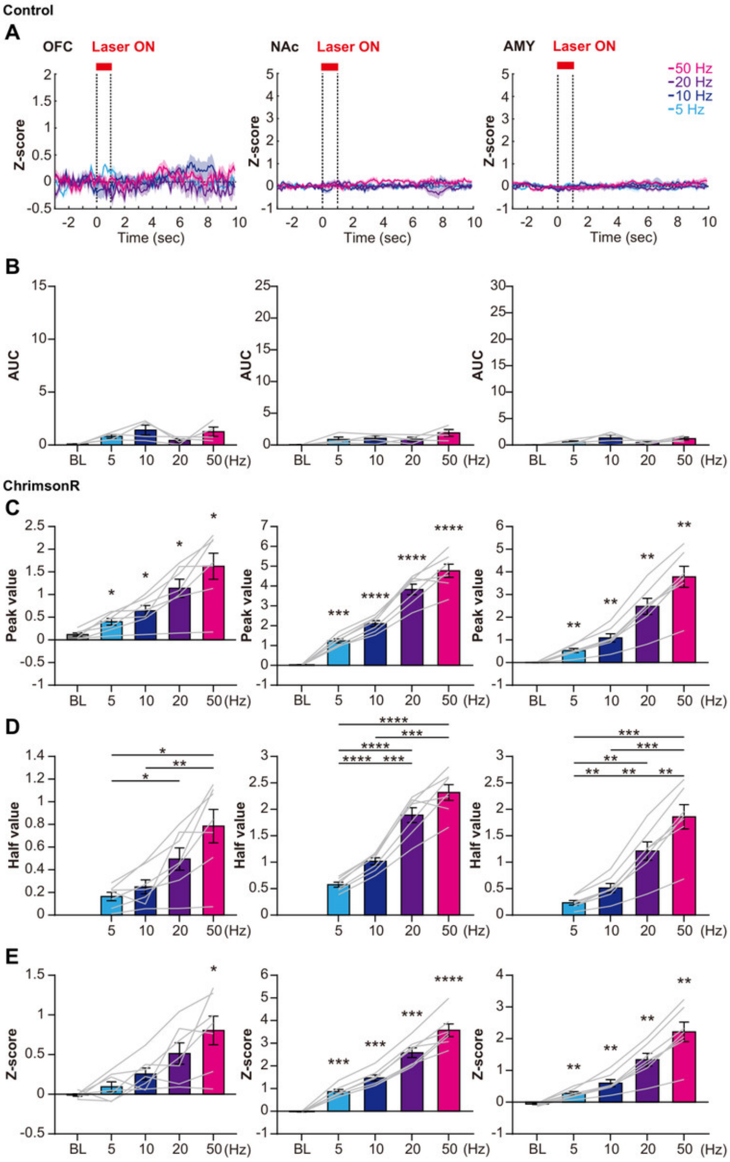


**Figure S2. Responses to laser stimulation in control mice expressing tdTomato without ChrimsonR, and additional measures of the response in ChrimsonR-expressing mice. Related to Figure 1.**

In A and B, control DAT-cre mice expressing tdTomato without ChrimsonR received laser stimulation of the VTA at 5, 10, 20, and 50 Hz (5 mW), and GRAB-DA2m signals were recorded from the OFC, NAc, and AMY (the BLA recording site of Figure 1).

(A) GRAB-DA2m signals (z-score) aligned to the onset of a 1-s laser stimulation, processed as in Figure 1I. Red bars, laser on; vertical dotted lines, onset and offset of the stimulation.

(B) Area under the positive part of the trace from 0 to 10 s after stimulation onset (AUC) at each frequency and at BL, as in Figure 1J and on the same scales.

In C–E, additional measures of the response are shown for the mice expressing ChrimsonR in Figures 1I–1L.

(C) Maximum z-score from 0 to 10 s after stimulation onset (Peak value) at each frequency. BL, the maximum from −1.0 to 0 s relative to stimulation onset, averaged over the four frequencies.

(D) Value at the first time point after the peak at which the signal had decayed to half of the peak or below (Half value).

(E) Mean z-score from 0 to 1 s after stimulation onset. BL, the mean from −1.0 to 0 s relative to stimulation onset, averaged over the four frequencies.

Traces and bars, mean ± SEM; gray lines, individual mice. AMY, the BLA recording site of Figure 1. $n = 4$ mice (3 male, 1 female) in A and B and $n = 7$ mice (2 male, 5 female) in C–E, the same mice as in Figures 1I–1L. (B–E) One-way repeated-measures ANOVA with Geisser–Greenhouse correction followed by Tukey's test over all pairs of conditions (BL and the four frequencies in B, C, and E; the four frequencies in D); the comparisons with BL are shown in B, C, and E, and the comparisons between frequencies in D. In B, no comparison was significant. *$p < 0.05$, **$p < 0.01$, ***$p < 0.001$, ****$p < 0.0001$. Full statistics are given in Table S2.

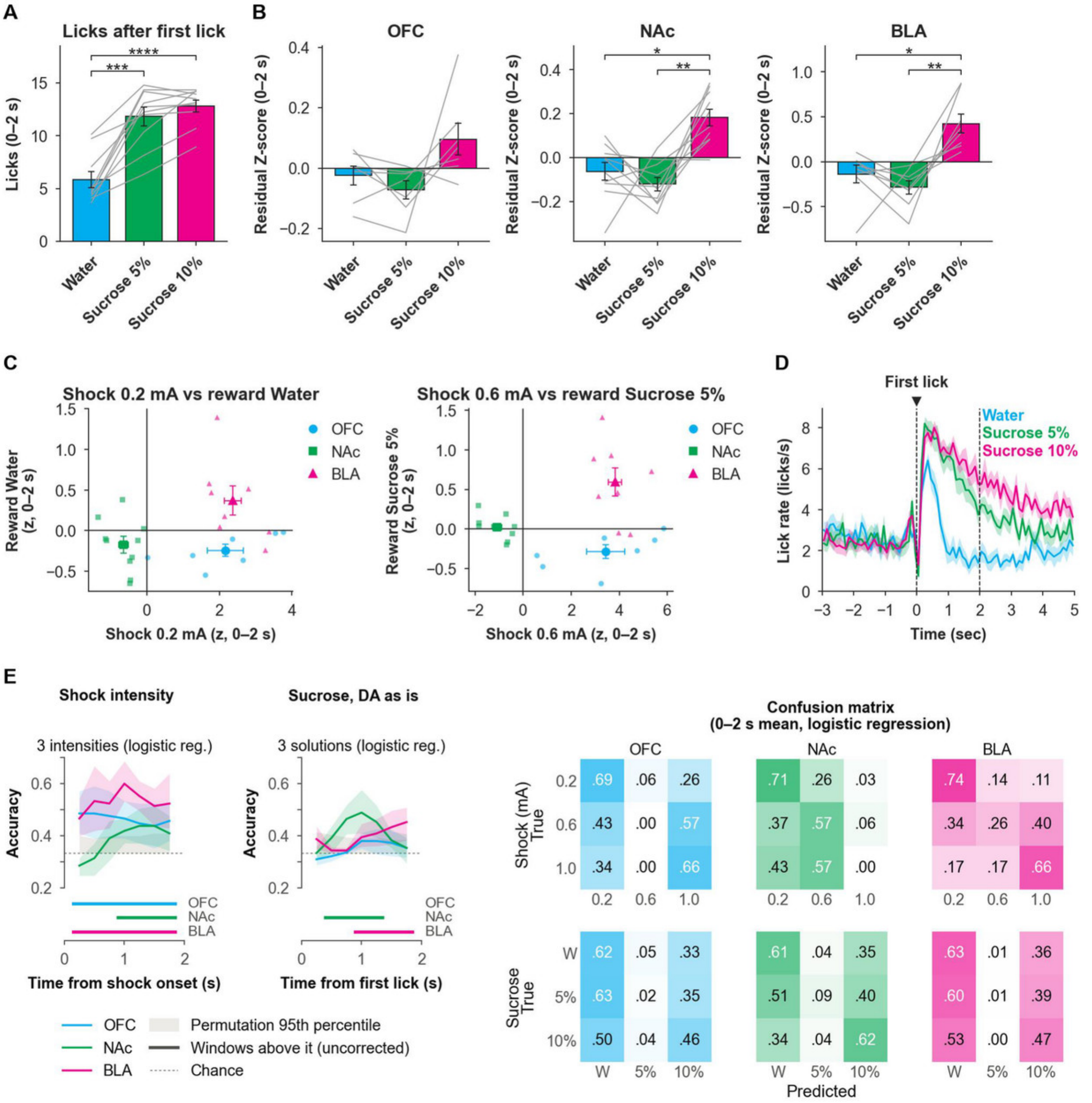


**Figure S3. Licking, responses to weaker stimuli, and single-trial decoding. Related to Figure 2.**

(A) Number of licks from 0 to 2 s after the first lick for each solution.

(B) Reward responses (mean z-score, 0–2 s after the first lick) after the number of licks was regressed out. For each mouse, the responses of all 60 trials were regressed on the number of licks regardless of the solution, and the residuals were averaged for each solution.

(C) As in Figure 2D, the response to the 0.2-mA shock plotted against that to water (left), and the response to the 0.6-mA shock plotted against that to 5% sucrose (right). Small dots, individual mice; large symbols, mean ± SEM of each region.

(D) Lick rate aligned to the first lick (triangle; 0.1-s bins) for each solution; the first lick itself was not counted. Dashed lines, 0 and 2 s after the first lick.

(E) Decoding of the condition from single trials. Left and middle, accuracy of the three-way decoding of shock intensity (left) and sucrose concentration (middle) from the dopamine signal of one region in 0.5-s windows (plotted at the window center) with logistic regression, trained and tested across mice (leave-one-mouse-out; the seven mice in which all three regions were recorded). Lines and shading, mean accuracy in mice not used for training and its 95% CI (bootstrap across mice); gray band, from chance to the 95th percentile of the permutation distribution (the highest of the three regions); bars below the traces, windows in which the accuracy of a region exceeded its own 95th percentile (uncorrected); dotted line, chance (1/3). Right, confusion matrices of the three-way decoding from the 0–2 s mean: the proportion of the trials of each true condition (rows) assigned to each condition (columns), pooled over the seven mice. Details are given in STAR Methods.

Bars in A and B, mean ± SEM; dots and gray lines, individual mice. Traces in D, mean ± SEM. $n = 7$ mice in the OFC, $n = 10$ in the NAc, and $n = 8$ in the BLA (B and C) and $n = 10$ mice (A and D), all male, the same mice as in Figure 2. (A and B) One-way repeated-measures ANOVA with Geisser–Greenhouse correction followed by Tukey's test; only pairs with $p < 0.05$ are marked. *$p < 0.05$, **$p < 0.01$, ***$p < 0.001$, ****$p < 0.0001$. Full statistics are given in Table S2.

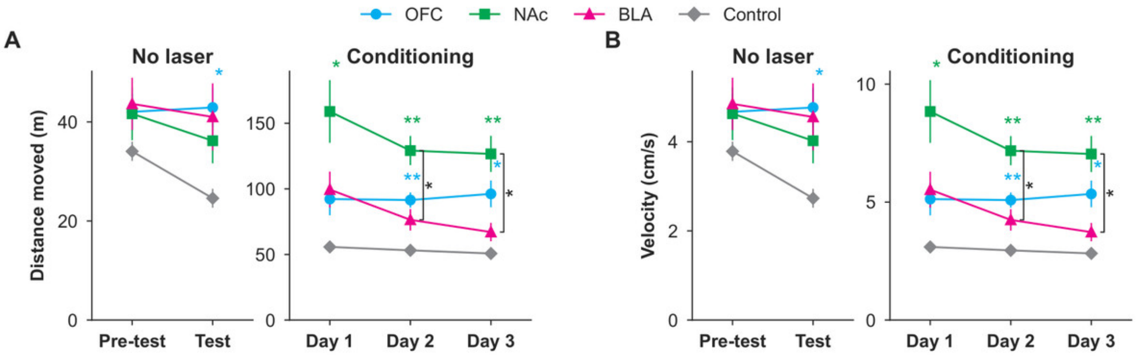


**Figure S4. Locomotion during the real-time place preference test with stimulation of dopamine terminals in the OFC, NAc, or BLA. Related to Figure 2.**

(A) Distance moved in each session.

(B) Mean velocity in each session.

Mice expressing ChR2 in VTA dopamine neurons received laser stimulation in the Laser-ON chamber through fibers in the OFC (circles), NAc (squares), or BLA (triangles), and control mice expressed EYFP (diamonds), as in Figures 2E–2I. Left, sessions without stimulation (No laser; Pre-test and Post-test, 15 min each); right, conditioning sessions (Days 1–3, 30 min each). Because the sessions differed in length, the two phases are shown on separate axes and were analyzed separately. Symbols, mean ± SEM. $n = 7$ mice with fibers in the OFC (2 male, 5 female); $n = 6$ with fibers in the NAc, $n = 6$ in the BLA, and $n = 6$ controls, all female; the same mice as in Figures 2E–2I. Two-way mixed ANOVA (group × day) with Geisser–Greenhouse correction for each phase, followed by Tukey's test over all six pairs of groups on each day, as in Figure 2F. Colored asterisks above a symbol, difference from the control group on that day; black brackets, differences between regions. *$p < 0.05$, **$p < 0.01$. Full statistics are given in Table S2.

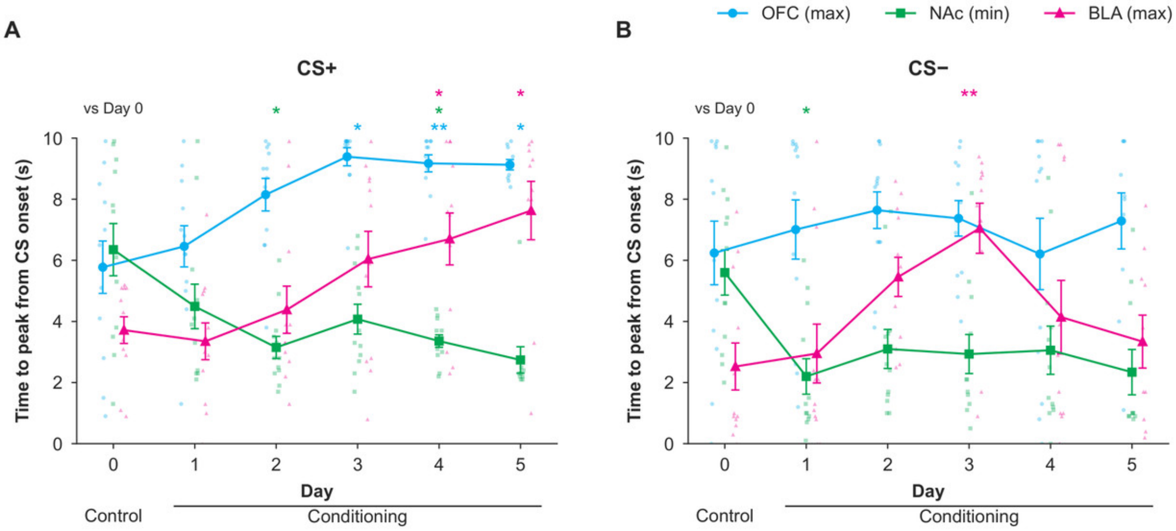


**Figure S5. Time to the peak of the dopamine response during the CS across days of fear conditioning. Related to Figure 3.**

Time from CS onset to the maximum (OFC and BLA) or the minimum (NAc) of the dopamine signal during CS+ (A) and CS− (B) on Days 0–5. For each mouse and day, the signals of the 10 trials (z-score; the mean of the 5 s before CS onset subtracted) were averaged and smoothed with a 1-s moving average within 0–10 s, and the time of the maximum or minimum from 0 to 10 s was taken. Lines, mean ± SEM across mice; small symbols, individual mice (circles, OFC; squares, NAc; triangles, BLA). Day 0, control session without the US; Days 1–5, conditioning. $n = 12$ mice on Days 0–4 and $n = 10$ on Day 5, all male. For each region and CS, mixed-effects analysis with Geisser–Greenhouse correction followed by Tukey's test over all pairs of days; asterisks above the axes, comparisons with Day 0 (region color). *$p < 0.05$, **$p < 0.01$. Full statistics are given in Table S2.

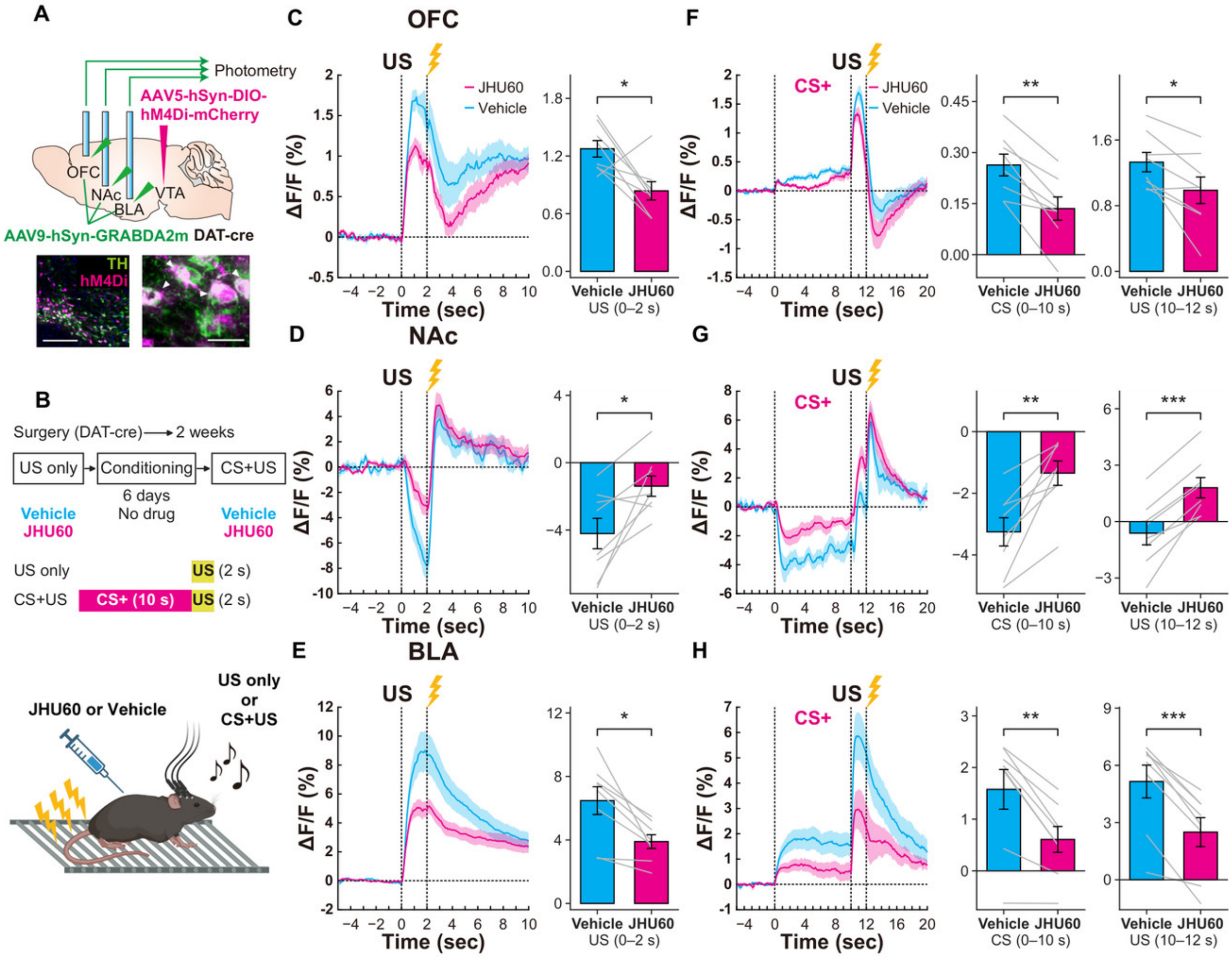


**Figure S6. Chemogenetic inhibition of VTA dopamine neurons reduces dopamine responses to the US and to the CS+ in the OFC, NAc, and BLA. Related to Figure 3.**

(A) Top, experimental design. AAV5-hSyn-DIO-hM4Di-mCherry was injected into the VTA and AAV9-hSyn-GRAB-DA2m into the OFC, NAc, and BLA of DAT-cre mice, and optical fibers were implanted above the three recording sites for fiber photometry. Bottom, hM4Di-mCherry (magenta) and tyrosine hydroxylase (TH, green) in the VTA at low (left, ×10) and high (right, ×40) magnification; blue, DAPI; arrowheads, neurons expressing both. Scale bars, 200 µm (left) and 20 µm (right).

(B) Schedule. At least 2 weeks after surgery, mice received foot shocks without a cue (US only) on 2 days, one with each injection, then fear conditioning with CS+ only (no lever and no CS−) without drug for 6 days, and then CS+–US pairings on 2 days, one with each injection. JHU37160 (JHU60; 0.3 mg/kg) or vehicle was injected i.p. 30 min before each US-only and CS+–US session, one condition per day. The order was counterbalanced across mice. CS+, 4-kHz tone pips (5 Hz) or a continuous 10-kHz tone, 10 s; US, foot shock, 0.35 mA, 2 s.

(C–E) Dopamine responses to the US alone in the OFC (C), NAc (D), and BLA (E) under vehicle (cyan) and JHU60 (magenta). Left, GRAB-DA2m signals ($\Delta F/F$, %) aligned to US onset; the mean of the 5 s before US onset was subtracted from each trace. Vertical dashed lines, US onset and offset (0 and 2 s). Right, mean $\Delta F/F$ during the US (0–2 s) for each mouse under the two conditions; gray lines connect the same mouse.

(F–H) Dopamine responses to CS+ followed by the US after fear conditioning, as in C–E but aligned to CS+ onset. Dashed lines, CS+ onset (0 s) and US onset and offset (10 and 12 s). Right, mean $\Delta F/F$ during CS+ (0–10 s) and during the US (10–12 s).

Traces and bars, mean ± SEM. $n = 8$ mice (3 male, 5 female), the same mice in all panels. (C–H) Paired t-test (two-tailed) between vehicle and JHU60 with Holm–Šídák correction over the three regions within each epoch. *$p < 0.05$, **$p < 0.01$, ***$p < 0.001$. Full statistics are given in Table S2.

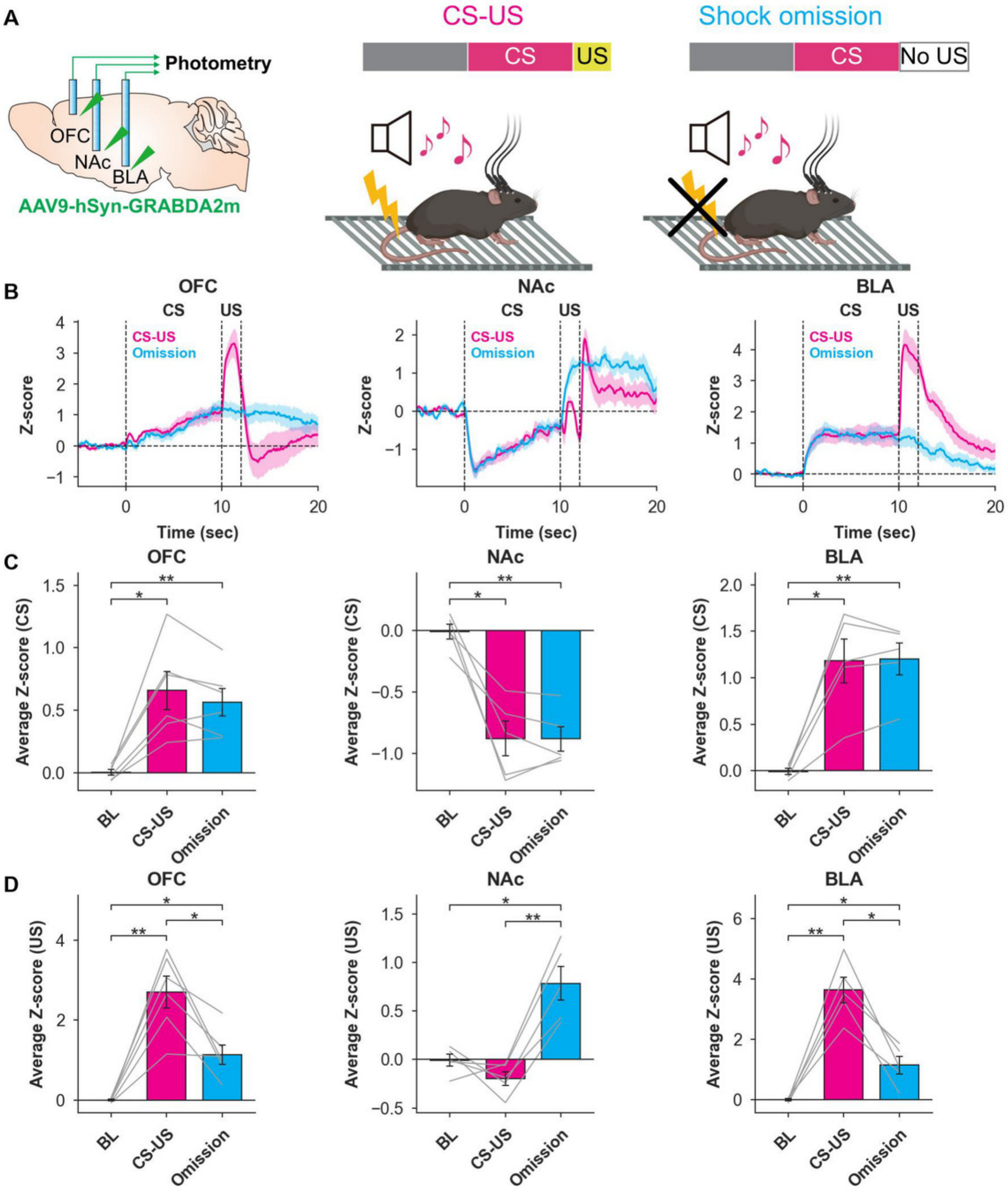


**Figure S7. Dopamine responses in a separate test session with omission trials only. Related to Figure 4.**

(A) Trial types. The session contained 20 CS–US trials and 10 omission trials (CS without the US). BL, baseline.

(B) GRAB-DA2m signals in the OFC, NAc, and BLA aligned to CS onset for CS–US (magenta) and omission (cyan) trials, processed as in Figure 4B. Vertical dashed lines, CS onset (0 s) and US onset and offset (10 and 12 s).

(C) Mean z-score during the CS window (0–10 s after CS onset) on each trial type and during the baseline window (BL, −1 to 0 s, averaged over the two trial types).

(D) Mean z-score during the US window (10–12 s after CS onset) on each trial type and during the baseline window.

Traces and bars, mean ± SEM; gray lines, individual mice. $n = 6$ mice (5 male, 1 female) for the OFC and $n = 5$ mice (all male) for the NAc and BLA, the same mice as in Figure 4. (C and D) One-way repeated-measures ANOVA with Geisser–Greenhouse correction across the three windows followed by Tukey's test; only pairs with $p < 0.05$ are marked. *$p < 0.05$, **$p < 0.01$, ***$p < 0.001$. Full statistics are given in Table S2.

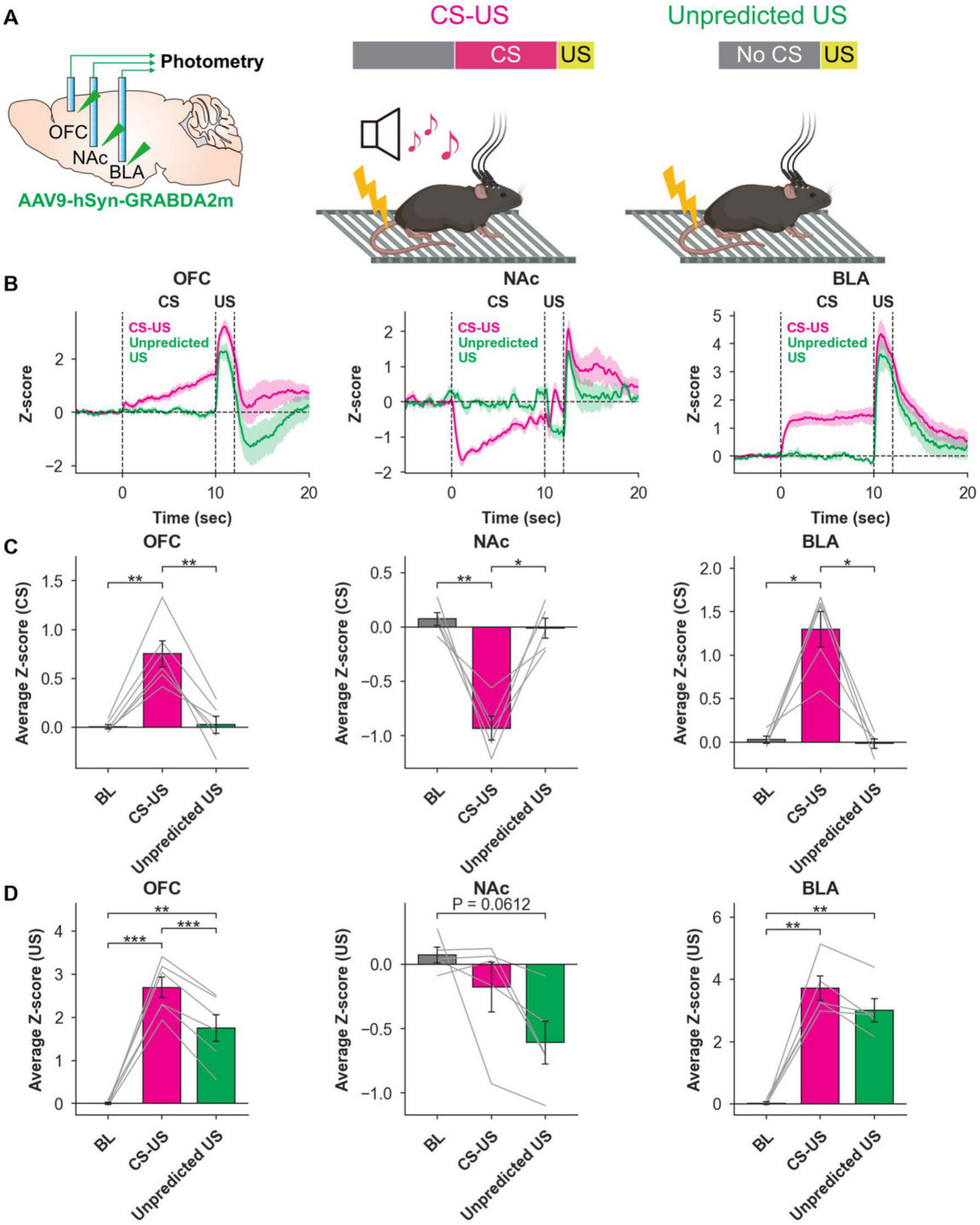



**Figure S8. Dopamine responses in a separate test session with unpredicted-shock trials only. Related to Figure 4.**

(A) Trial types. The session contained 20 CS–US trials and 10 unpredicted-shock trials (US without the CS). BL, baseline.

(B) GRAB-DA2m signals in the OFC, NAc, and BLA for CS–US (magenta) and unpredicted-shock (green) trials, processed as in Figure 4B; unpredicted-shock trials were aligned 10 s before the shock. Vertical dashed lines, CS onset (0 s) and US onset and offset (10 and 12 s).

(C) Mean z-score during the CS window (0–10 s) on each trial type and during the baseline window (BL, −1 to 0 s, averaged over the two trial types).

(D) Mean z-score during the US window (10–12 s) on each trial type and during the baseline window. For the NAc, the p value of the comparison between BL and the unpredicted shock is shown.

Traces and bars, mean ± SEM; gray lines, individual mice. $n = 6$ mice (5 male, 1 female) for the OFC and $n = 5$ mice (all male) for the NAc and BLA, the same mice as in Figure 4. (C and D) One-way repeated-measures ANOVA with Geisser–Greenhouse correction across the three windows followed by Tukey's test; only pairs with $p < 0.05$ are marked, except for the p value shown in D. *$p < 0.05$, **$p < 0.01$, ***$p < 0.001$. Full statistics are given in Table S2.

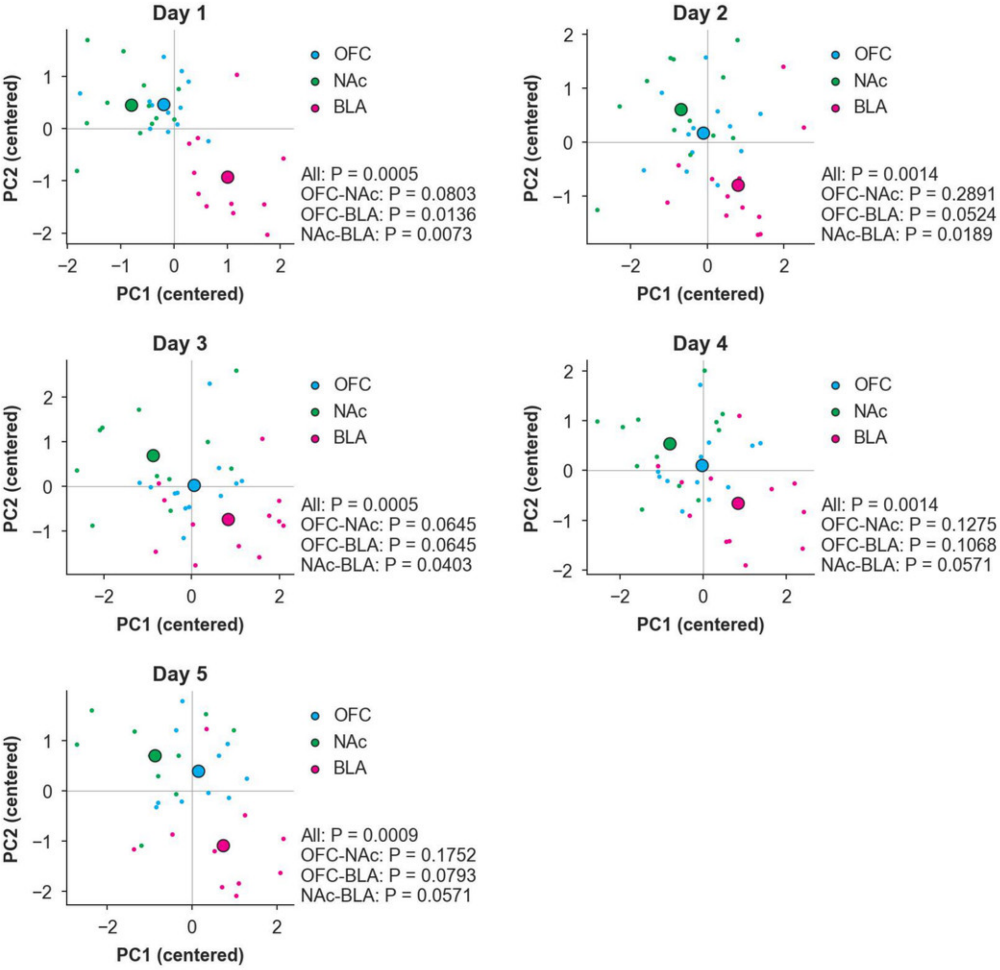



**Figure S9. The OFC, NAc, and BLA differ in the pattern of predictor contributions on each day of fear conditioning. Related to Figure 5.**

Scores on the first two principal components of the $\Delta R^2$ values of the seven predictors, as in Figure 5D, shown separately for Days 1–5 after the mean of the three regions of the same mouse and day was subtracted from each fit (centered). The centered values were projected onto the loadings of Figure 5D. Small dots, individual mice; large circles, mean of each region. p values in each panel: All, within-subject permutation test of the difference between regions in the seven-dimensional $\Delta R^2$ pattern (region labels permuted within each mouse; 10,000 permutations), with Holm–Šídák correction over the 5 days; OFC-NAc, OFC-BLA, and NAc-BLA, sign-flip permutation tests between pairs of regions (all sign patterns), with Holm–Šídák correction over the 15 tests (3 pairs × 5 days). $n = 12$ mice on Days 1–4 and $n = 10$ on Day 5, all male. Full statistics are given in Table S2.
